# Limits on detecting next-trial thalamic effects of optogenetic inhibition of anterior lateral motor cortex in mice

**DOI:** 10.64898/2026.12.17.774791

**Authors:** Faraz Shamim, Diamond Rawat, Bishal Bidari

**Affiliations:** KIST Medical College and Teaching Hospital

## Abstract

Interleaving optogenetic perturbations with control trials assumes that the effects of light do not persist into the next trial. We asked whether photoinhibition of anterior lateral motor cortex (ALM) changes instruction-associated thalamic activity on the next unperturbed trial and how much carryover the recordings could exclude. We analysed left-thalamic recordings from seven Ai32×PV-Cre mice performing a delayed-response task with unilateral ALM photoinhibition during the delay. On the perturbed trial, thalamic firing decreased and behaviour shifted. Suppression was smaller than previously reported and failed the agreement criterion. On unperturbed trials, we compared the separation of the two instructions along a cross-validated late-delay thalamic projection according to whether the preceding trial involved light. After no-light trials, discrimination fell short of the prespecified stability criterion (mean area under the receiver operating characteristic curve [AUC] 0.56, with 4 of 7 mice reaching 0.55). The prespecified contrast (previous light minus previous no light) was −0.035 training SD (animal-level 95% interval −0.246 to 0.176), compared with a separation of 0.15 training SD after no-light trials. In the full exploratory comparison of the projection, logistic regression and shrinkage discriminant analysis across nine windows, mean AUC reached at most 0.584 in thalamus and 0.611 in left ALM. Simulations conditional on the observed scores and an additive injection model detected a loss of 0.15 training SD, slightly larger than the history-blind separation, in only 31.8% of datasets. Light never followed light, and the assignment rule was undocumented, so the contrast is observational. These recordings neither establish nor exclude carryover.

## Introduction

Optogenetic silencing allows investigators to test when a brain region contributes to behaviour. Interpreting a brief, precisely timed perturbation requires knowing how long its effects last. When unperturbed trials serve as interleaved controls, the comparison assumes that a perturbation leaves the next trial unchanged. Recent trial history shapes behaviour [1, 2] and neural activity [1], and a perturbation can in principle leave a trace of its own. In an interval-timing task, for example, perturbing the anterior lateral motor cortex (ALM) shortly before reward changed anticipatory licking on the following probe trial [3]. Whether a perturbation also alters the neural representation of the upcoming action on the next trial of a delayed-response task is a separate question, and one that bears on how control trials should be interpreted.

The mouse ALM and the thalamic nuclei with which it forms a loop provide a well-characterised system in which to ask it. During the delay of a whisker-instructed lick task, ALM activity predicts the direction of the upcoming lick [4, 5, 6, 7]. Silencing ALM reduces thalamic activity, and silencing the thalamus reduces ALM activity [8]. Studies of this circuit typically deliver the light on about a quarter of trials, which the source describes as randomly determined, and compare them with the remaining trials [8, 9]. Any effect of a light trial on the following trial would therefore lie inside the control condition of the central comparison in this literature.

Across auditory and tactile delayed-response tasks, optogenetic manipulation on one trial showed little association with performance or with the pre-sample spike rate of ALM pyramidal cells on the next trial [10]. Those analyses concerned mean firing rate in a presample window and behavioural accuracy. They did not examine whether the population activity that carries the instructed action in the late delay, in the thalamic component of the loop, is the same after a perturbation trial as after an unperturbed one. We did not find a report of this comparison in a targeted but non-systematic search of the literature. A public archive of extracellular recordings from this circuit [8], which has also been reused for other purposes [11], allows the question to be examined.

Here we analysed thalamic recordings from mice in which the left ALM was photoinhibited during the delay epoch. We first used the immediate effects of the light on thalamic firing and behaviour as a benchmark against the source study. Our primary question was how instruction-associated thalamic activity on a no-light trial differs when the preceding trial was a light trial rather than a no-light trial, and what difference the data can exclude. The primary endpoint was prespecified: the difference between the two histories in the separation of the two instructions along a cross-validated projection of late-delay population activity, with the animal as the unit of inference. The readout discriminated the instructions weakly and failed its prespecified stability criterion. We therefore investigated, in one bounded and separately planned exploratory analysis, whether the weakness reflects the decoder, the time window, the size of the recorded populations or the choice of label, and how often this readout could detect a simulated loss of instruction separation. The answer determines how much the recordings can say about carryover, and we report it alongside the primary result.

## Results

### Cohort and perturbation schedule

We analysed extracellular recordings from the left thalamus of Ai32×PV-Cre mice performing a delayed-response task, in which the left ALM was photoinhibited during the delay on a minority of trials (Fig. 1). The cohort comprised 40 sessions from 7 animals and 390 wide-spiking units. Light never followed light: of 2,041 eligible pairs in which a light trial followed a no-light trial, none was followed by a light trial of either configuration, and light trials were almost always three to six trials apart (Supplementary Table S3). The source documents no spacing rule [8], so history and target are not independently assigned here and the comparison is an association between realised histories; without a documented sequential assignment rule, a causal reading is not available.

**Figure 1.**
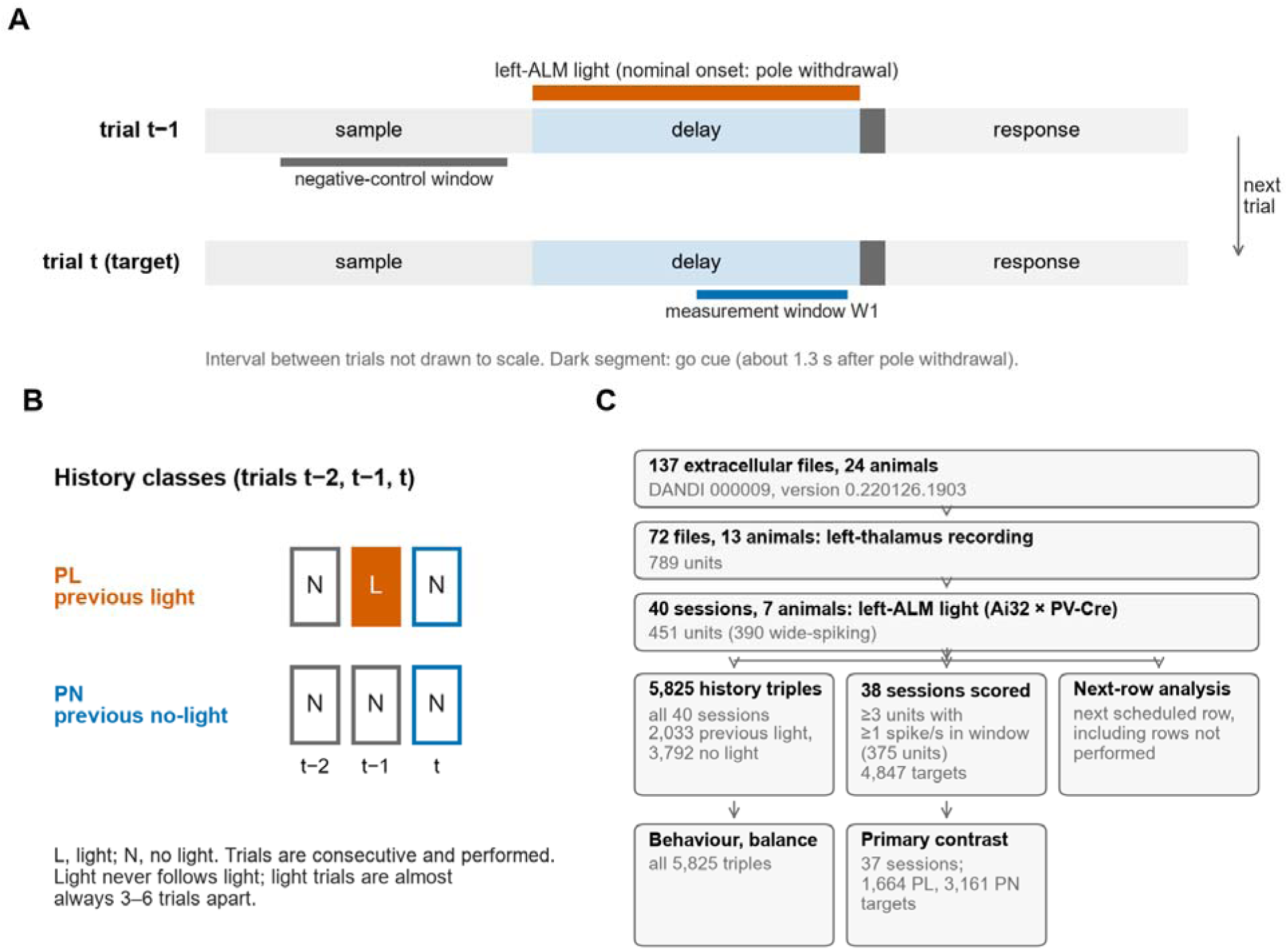
Design and cohort. (A) Two consecutive trials. In trial *t* − 1, left-ALM light (orange) was delivered over the delay; the target trial *t* had no light. The measurement window W1 (0.65–1.25 s after pole withdrawal) and the negative-control window (sample epoch of trial *t*⍰−⍰1) are marked. (B) History classes. (C) Cohort flow from the archive. Valid triples of all 40 sessions feed the behavioural and balance analyses, sessions with at least three qualifying units feed the held-out scores, and those with at least three targets in each class-by-instruction cell feed the primary contrast. PL, previous light; PN, previous no-light.

Previous-light (PL) targets are no-light trials that follow a light trial; previous-no-light (PN) targets follow a no-light trial; trial *t* − 2 is unperturbed in both classes. Earlier history still differs: light occurred at *t* −3 for none of the 2,033 PL targets (0%) but for 1,540 of the 3,792 PN targets (40.6%) (Supplementary Note 6). After the history rules, 5,825 valid triples remained (2,033 PL, 3,792 PN; Fig. 1 and Supplementary Table S3).

### Same-trial effects of ALM photoinhibition

Photoinhibition lowered thalamic firing in the direction reported by the source study but with a smaller magnitude (Fig. 2A,B). In the 20–120 ms window after the nominal onset, the ratio of mean rates on light to no-light trials was 0.55 over 390 units from 7 animals (animal-level mean 0.58, 95% interval 0.41–0.76). Of the 390 units, 323 (82.8%) were lower on light trials, below the prespecified agreement criterion of 85%. The source reports 25% of control for units near the centre of the thalamic region, measured from the actual photostimulus onset [8]. A window shifted by 72 ms, motivated by an onset delay seen in one intracellular file (exploratory), gave 0.78.

**Figure 2.**
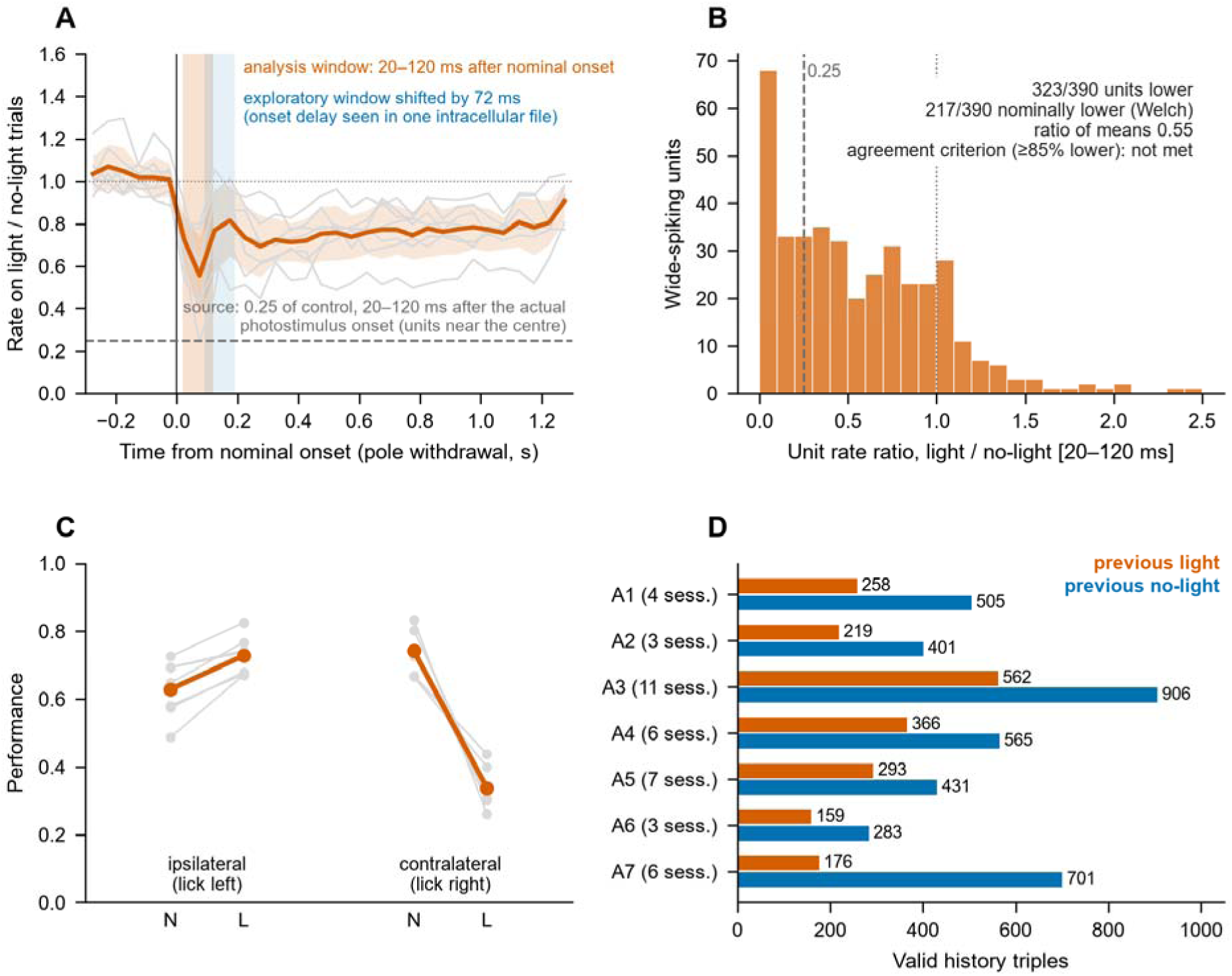
Same-trial effects of left-ALM photoinhibition. (A) Ratio of firing rate on light to no-light trials around pole withdrawal (grey, animals; orange, cohort mean with 95% *t*-interval; 7 animals). The orange band is the analysis window, 20–120 ms after the nominal onset (pole withdrawal); the blue band is the exploratory window shifted by 72 ms. The dashed line is 0.25 of control, reported by the source for units near the centre of the thalamic region and measured relative to the actual photostimulus onset, which is not recorded here; it is not directly comparable. (B) Unit rate ratios in the analysis window (ratios above 2.5 clipped); counts of nominally lower units are from unit-level Welch tests, uncorrected. (C) Performance (correct among correct plus incorrect) on no-light (N) and light (L) trials (grey, animals; orange, mean). (D) Valid history triples per animal and class (sessions in parentheses; animals A1–A7 numbered by sorted subject identifier).

Behaviour moved in the direction reported by the source (Fig. 2C). Performance on contralateral instructions fell from 0.74 to 0.34 on light trials (difference −0.40; 95% interval −0.51 to −0.29) and rose for ipsilateral instructions (0.63 to 0.73).

### Instruction-associated thalamic activity on the next trial (primary endpoint)

We first tested whether the projection distinguished the two instructions on held-out trials. Before linking scores to trial histories, we obtained a mean AUC of 0.55 across 38 scored sessions (4,847 targets), with 4 of 7 animals reaching 0.55. The history-blind separation was 0.14 training SD, below the 0.5 required to retain the proposed equivalence margin. After linking histories, we assessed stability on targets following no-light trials. Mean AUC was 0.56 and 4 of 7 animals reached 0.55. Neither the full set nor this prespecified subset met the stability thresholds (mean AUC ≥0.60 and at least five animals with AUC ≥0.55). We therefore report the estimated contrast and its interval without claiming equivalence.

The previous-light minus previous-no-light contrast of the instruction separation was −0.035 training SD (animal-level 95% interval −0.246 to 0.176; sign-flip *p* = 0.70; Fig. 3A, Table 1), against a mean separation of 0.15 after no-light trials (0.12 after light trials). The half-width of the interval is 1.38 times that separation, so the interval is compatible with no change, with loss of the separation and with a similar increase. The separation is imprecise (negative in two animals), and the 90% interval lies inside none of the margins ±0.05, ±0.10 (proposed) and ±0.20. A post hoc variant that treats windows beyond the observation horizon as missing and selects units within training partitions gave −0.016 (−0.213 to 0.181; Fig. 3B), with AUC after a no-light trial between 0.556 and 0.558 in every variant (Supplementary Note 7). The negative control, which applies the procedure to the sample epoch of trial *t*−1 before the light, gave −0.078 (−0.279 to 0.122; Fig. 3C): the interval includes zero, is as wide as the primary one, and shows the precision of the estimate rather than balance between the classes. Across the 16 sensitivity analyses of the protocol, cohort means ranged from −0.058 to 0.109, with 0 of 16 intervals excluding zero (Fig. 3D; Supplementary Notes 2 and 6).

**Figure 3.**
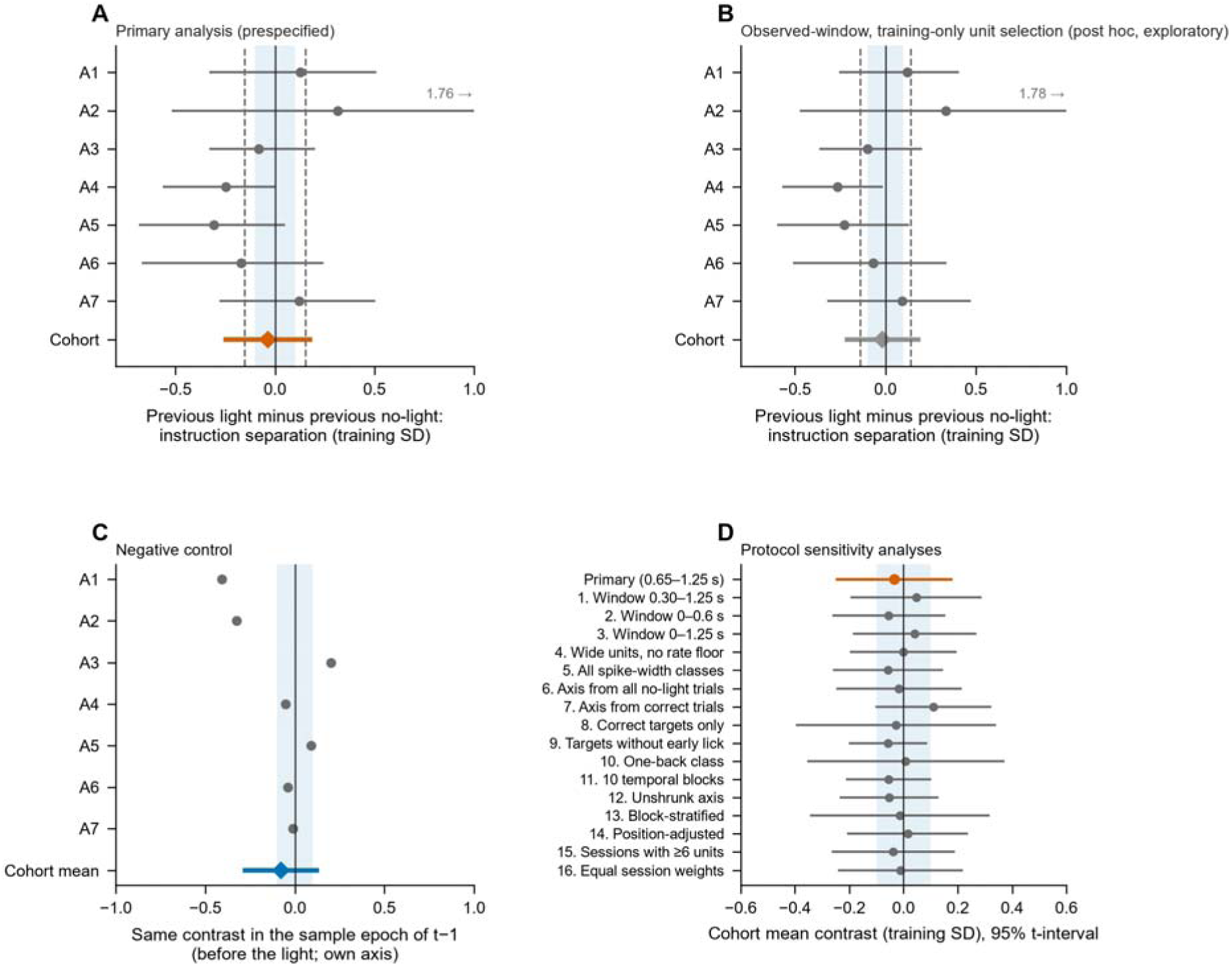
Previous-trial light and instruction-associated activity on the next trial. (A) Primary analysis (prespecified): contrast in the instruction separation (previous light minus previous no-light, training SD) for each animal with moving-block bootstrap 95% intervals, and the cohort mean with its 95% *t*-interval (orange). The blue band is the proposed margin (±0.10), which is not a result; dashed lines are plus and minus the mean separation after no-light trials. One interval extends beyond the axis (limit printed). (B) The same contrast in the observed-window analysis with training-only unit selection (post hoc, exploratory; same scale). (C) Negative control in the sample epoch of trial *t* − 1. (D) Cohort mean and 95% interval in the primary analysis (orange) and the 16 sensitivity analyses of the protocol (Supplementary Note 2 lists departures from the protocol).

**Table 1.** Individual animals. Sessions and scored targets per animal and class, held-out AUC of the instruction projection, separation after a no-light trial, contrast Δ (previous light minus previous no-light, training SD) with the block-bootstrap 95% interval, late-delay rate difference (spikes/s) and next-trial performance difference. The cohort row gives animal-level means, with the 95% *t*-interval for the contrast only. The AUC uses all 4,847 scored targets (38 sessions); the separation and the contrast use the 37 sessions with at least three targets in each class-by-instruction cell. Animal A2 contributed one session; its interval extends to 1.760. Limits come from one random stream of 2,000 draws and vary with the stream (Supplementary Note 8): the upper limit of A4 (−0.004) lies within that variation of zero (mean over 40 further streams of the same population 0.006), so the interval is not read as excluding zero.

| Animal | Sessions | Scored targets PL/PN | Readout AUC | Separation after no-light | Contrast Δ (training SD) | Rate diff. (spikes/s) | Perf. diff. |
|---|---|---|---|---|---|---|---|
| A1 | 4 | 239/467 | 0.51 | 0.001 | 0.13 [−0.33, 0.50] | 0.36 | 0.047 |
| A2 | 1 | 28/42 | 0.58 | −0.15 | 0.31 [−0.51, 1.76] | 0.42 | −0.034 |
| A3 | 10 | 512/839 | 0.56 | 0.24 | −0.08 [−0.32, 0.19] | 0.24 | 0.035 |
| A4 | 6 | 317/495 | 0.60 | 0.55 | −0.25 [−0.56, −0.004] | 0.18 | −0.052 |
| A5 | 7 | 264/392 | 0.51 | 0.07 | −0.31 [−0.68, 0.05] | 0.38 | −0.065 |
| A6 | 3 | 133/239 | 0.48 | −0.04 | −0.17 [−0.66, 0.24] | −0.02 | −0.016 |
| A7 | 6 | 171/687 | 0.61 | 0.40 | 0.12 [−0.27, 0.50] | −0.13 | 0.031 |
| Cohort | 37 | 1,664/3,161 | 0.55 | 0.15 | −0.03 [−0.25, 0.18] | 0.21 | −0.008 |

### What limits instruction decoding?

Because the stability criterion failed, one bounded exploratory investigation, specified before it was run (Methods), asked whether the weakness reflects the decoder, the time window, the population size or the choice of label.

Alternative decoders. Neither regularised logistic regression (D1) nor shrinkage linear discriminant analysis (D2) met the improvement criterion fixed beforehand (a paired AUC gain of at least 0.03 over the projection, D0, with an interval excluding zero). In W1, on the 3,160 targets scored by all three, mean AUCs were 0.554 (D0), 0.541 (D1) and 0.538 (D2) (Table 2); D1 minus D0 was −0.013 (−0.073 to +0.046). The prespecified readout gave 0.553 on the 3,151 of these targets that it also scored. In the whole delay both were nominally above D0 (D1 minus D0 +0.014; D2 minus D0 +0.020; Supplementary Note 9) but below the criterion. None of 18 candidate decoder–window readouts met the criteria fixed beforehand for an improved readout.

**Table 2.** Held-out instruction decoding in the exploratory investigation. Cohort mean AUC (95% animal-level interval) and number of animals at or above 0.55, for targets after a no-light trial that all three decoders scored. Window W1 is 0.65–1.25 s after pole withdrawal. Decoders were trained on reference trials with temporally blocked cross-validation.

|  | Thalamus |  | Left ALM |  |
| Decoder | W1 | Delay 0–1.2 s | W1 | Delay 0–1.2 s |
|---|---|---|---|---|
| Projection (D0) | 0.554 [0.502, 0.607] (4/7) | 0.555 [0.497, 0.613] (3/7) | 0.574 [0.536, 0.612] (5/7) | 0.593 [0.546, 0.641] (5/7) |
| Logistic regression (D1) | 0.541 [0.476, 0.606] (3/7) | 0.570 [0.513, 0.626] (4/7) | 0.594 [0.547, 0.640] (6/7) | 0.611 [0.569, 0.653] (6/7) |
| Shrinkage LDA (D2) | 0.538 [0.473, 0.603] (3/7) | 0.575 [0.522, 0.628] (4/7) | 0.600 [0.546, 0.654] (5/7) | 0.609 [0.551, 0.666] (6/7) |

Time window. No window gave a thalamic cohort mean AUC of 0.60 or more (highest 0.584 over nine windows and three decoders; lowest 0.487; Fig. 4A, Supplementary Table S8). The first 0.4 s of the delay was nominally the best window (D2 minus W1 +0.045, +0.007 to +0.083), but it did not reach the criterion fixed beforehand for a temporal shift (an advantage of 0.05 over W1).

**Figure 4.**
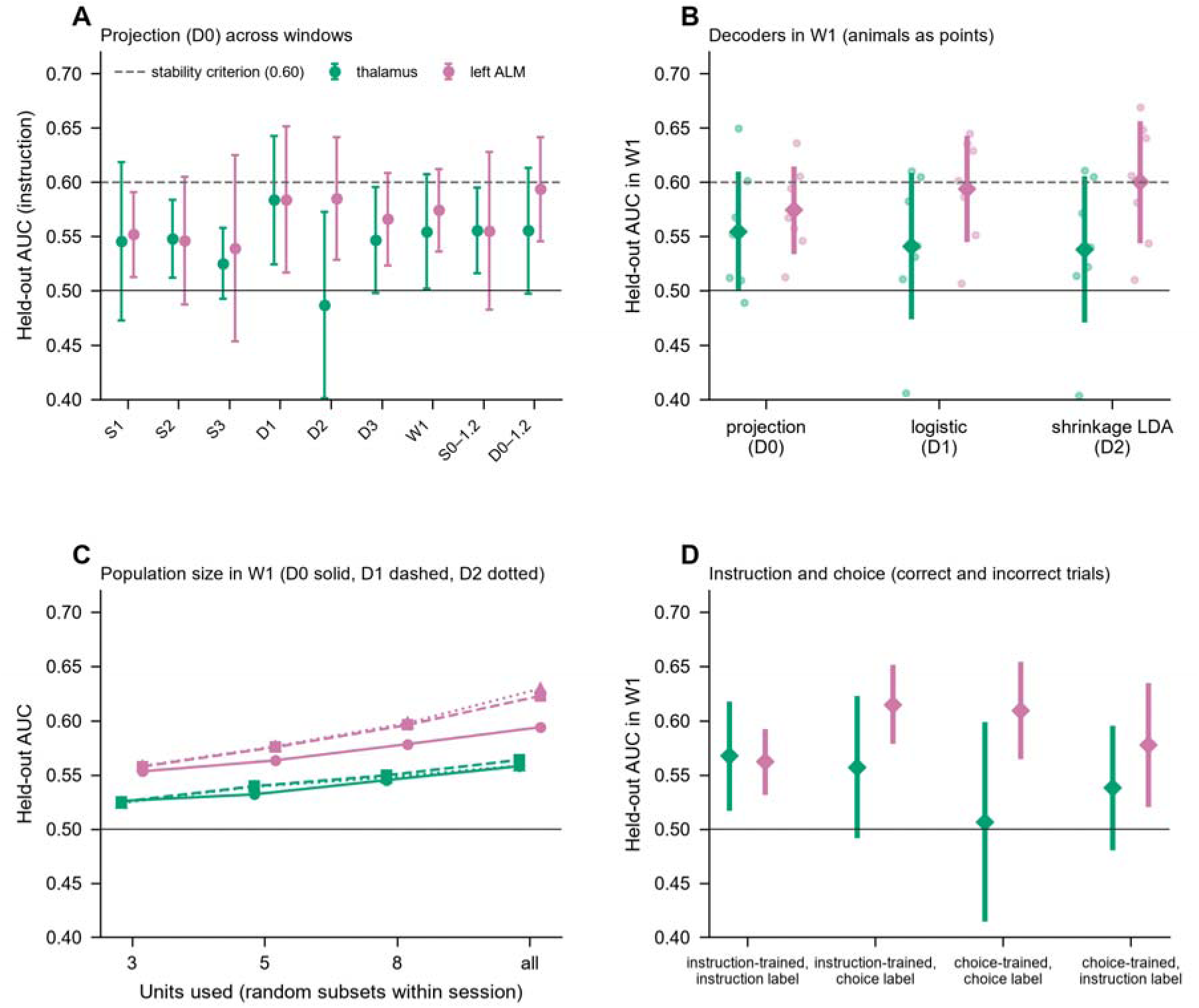
Exploratory investigation of the instruction readout. (A) Held-out AUC of the projection (D0) in nine windows (window labels S1–S3 and D1–D3 stand for the plan windows SMP1–SMP3 and DLY1–DLY3, 0.4 s segments of the sample and delay epochs, and S0–1.2 and D0–1.2 for SMP_ALL and DLY_ALL, the whole sample and delay; W1; the labels refer to windows, not to decoders) for thalamus and left ALM (mean and 95% animal-level interval). The dashed line is the stability criterion of the plan (0.60). (B) The three decoders in W1; points are animals. (C) Mean AUC in W1 against the number of units drawn from each session (random subsets within session; all units at right) for the sessions that reached eight units; thalamus and left ALM, three decoders. (D) AUC in W1 for the instruction and choice labels with decoders trained on either label (correct and incorrect trials only). All panels are exploratory.

Population size. Held-out AUC rose with the number of units drawn from a session (Fig. 4C, Supplementary Table S9): in the 25 of 37 scored sessions (6 animals) that supplied eight units in every scored fold, the W1 AUC of logistic regression increased from 0.525 with three units to 0.550 with eight and 0.564 with all units, a slope of +0.017 per doubling (+0.008 to +0.027; positive in 22 of 25 sessions). Mean slopes were positive in all nine decoder–window combinations (intervals excluding zero in 6 of 9). Across 37 sessions, the number of qualifying units and the AUC were correlated (Spearman +0.39; +0.14 to +0.64), less clearly within animals (+0.18; −0.01 to +0.40). With all available units (3 to 18 per session) no combination reached a cohort mean of 0.60 (highest 0.590); sizes were not extrapolated.

Instruction and choice. Where responses are recorded as correct or incorrect, instruction and choice differ only on incorrect trials. In the thalamus, AUCs for the choice label and for the instruction label did not differ by the prespecified rule in 53 of 54 comparisons (decoder × window × training label); 1 favoured the instruction label and 0 the choice label (Fig. 4D, Supplementary Table S10). No thalamic comparison thus met the rule for choice dominance, which does not show that the two labels are equally well decoded, and the two cannot be separated on correct trials.

Positive control in left ALM. Applied to left-ALM recordings of Ai32×PV-Cre mice in the same archive (7 animals), the projection decoded the instruction in W1 with a mean AUC of 0.574 (0.536 to 0.612; 5 of 7 animals at or above 0.55), short of the recovery criterion of 0.60. The highest mean over windows and decoders in this cohort was 0.611. The pipeline decodes the instruction only modestly even where delay activity is known to carry the planned lick direction [5, 4]. In ALM, scores tracked choice: on incorrect targets the instruction label was decoded below chance (0.405; 0.323 to 0.487), and 2 of 54 comparisons favoured choice (2 favoured instruction; this ALM comparison was added after the control was not recovered). Small simultaneously recorded populations and this pipeline, rather than a thalamus-specific absence of instruction information, may therefore limit the readout. This does not show that the thalamic readout is valid.

### Sensitivity to simulated losses of instruction separation

To describe what this readout could reveal, we randomised the history labels of the observed held-out scores within blocks of 20 consecutive targets, added a known loss of instruction separation to previous-light targets and repeated the primary analysis (Fig. 5, Supplementary Table S11). The randomisation keeps between-block structure and any effect already in the scores, but it does not reproduce the full history sequence (for example the spacing of light trials or the imbalance of light at *t* −3); with no added loss the mean contrast was −0.015 training SD and the 95% interval excluded zero in 4.0% of 2,000 draws. A loss of 0.10 training SD (72% of the history-blind separation of 0.14) was detected in 17.9% and a loss of 108% (0.15) in 31.8%; detection of 80% was not reached up to a loss of 0.30 (216% of the separation: 74.7%). A 90% interval inside ±0.10 occurred in at most 1.2% of draws. Detection is conditional on the observed scores and on the injection model (an additive shift on this score sequence); it is not evidence about carryover and not a design-based power calculation.

**Figure 5.**
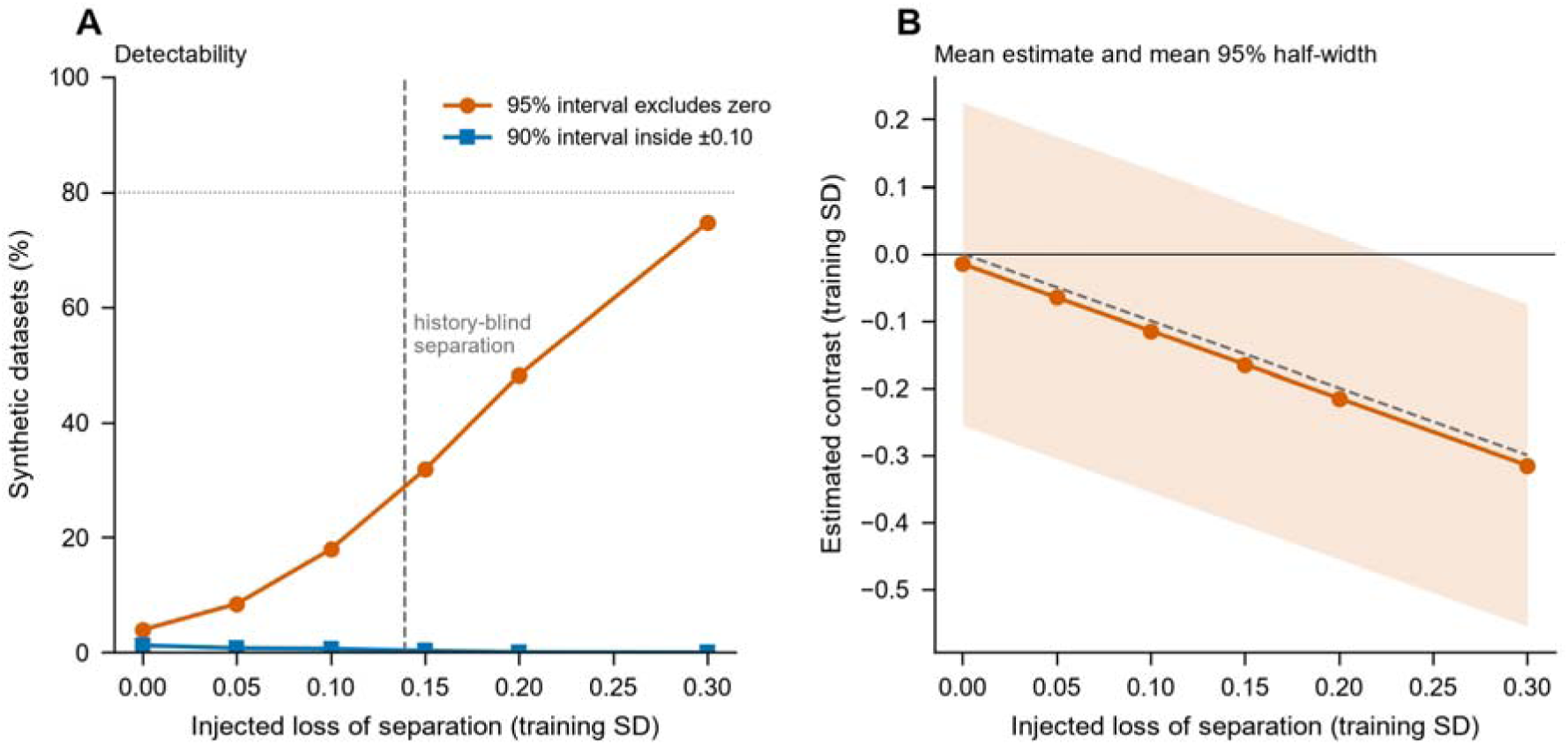
Synthetic detectability of a loss of instruction separation. History labels of the observed held-out scores were permuted within blocks of 20 consecutive targets, a known loss was added to previous-light targets and the primary analysis was repeated (2,000 draws per magnitude). (A) Percentage of datasets in which the 95% interval excluded zero (orange) or the 90% interval lay inside ±0.10 (blue). The dashed line is the history-blind separation (0.14 training SD). (B) Mean estimate with the mean 95% half-width; the dashed line is the injected effect (a loss, so negative).

### Behaviour and firing rate on the next trial (secondary)

Behaviour on the no-light trial that followed a light trial was close to that after a no-light trial (Fig. 6C). Accuracy among responded trials, averaged over instructions, differed by −0.008 (95% interval −0.050 to 0.034; previous light minus previous no-light).

**Figure 6.**
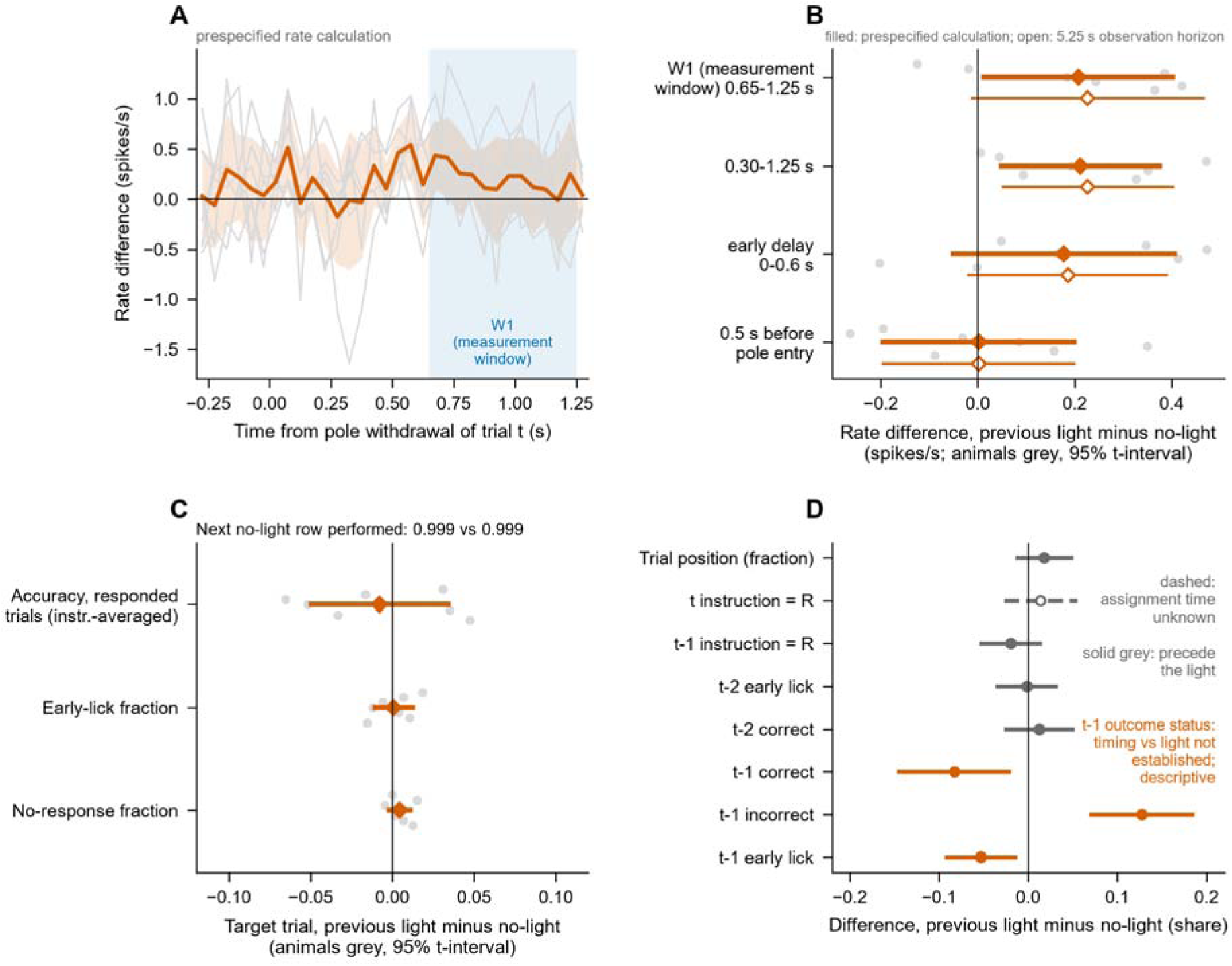
Next-trial firing rate, behaviour and descriptive comparisons. (A) Difference in firing rate (previous light minus previous no-light) over time in the target trial (grey, animals; orange, cohort mean with 95% interval), prespecified rate calculation. The blue band is W1, the measurement window of the instruction readout; the primary endpoint is the contrast of the instruction separation, not a firing rate. (B) Rate difference in four windows (filled, prespecified rate calculation; open, windows beyond the 5.25 s observation horizon treated as missing). The last window follows the intervention and is descriptive only. (C) Next-trial behaviour differences; the title gives the proportion of next scheduled no-light rows that were performed after a light and after a no-light trial. (D) Differences in variables that precede the light (grey; dashed, the target instruction, whose assignment time is not recorded) and descriptive differences in the outcome of trial *t* − 1 (orange; timing relative to the light not established), which were not adjusted for.

Mean late-delay firing of 375 qualifying units was higher after a light trial by 0.21 spikes/s (95% interval 0.01 to 0.40; mean rate after a no-light trial 7.0 spikes/s; Fig. 6A,B). With windows beyond the observation horizon treated as missing (post hoc) it was 0.23 spikes/s (−0.01 to 0.47), and leave-one-animal-out intervals excluded zero in 2 of 7 cases. The estimate is positive throughout but unadjusted for multiplicity and based on seven animals, so we regard the increase as an exploratory hypothesis. The classes also differ in the outcome of trial *t* − 1 (fewer correct, more incorrect and fewer early-lick responses after light; Fig. 6D); these variables may lie between the light and the next trial (their timing relative to the light is not established) and were not adjusted for.

## Discussion

Photoinhibition of the left ALM lowered thalamic firing and shifted behaviour on the trial in which it was delivered, in the direction reported by the source study. The recordings leave open whether this perturbation also altered instruction-associated thalamic activity on the next unperturbed trial. The primary contrast was −0.035 training SD (95% interval −0.246 to 0.176) against a separation of 0.15 after no-light trials. The interval is nominal and animal-level, and it is compatible with no change, with loss of the separation and with an increase of similar size. Because the readout failed its prespecified stability criterion, the near-zero estimate is not evidence that the perturbation leaves the next trial untouched. With this readout, even a loss as large as the observed instruction separation could often escape detection.

Why the readout is weak. The exploratory investigation narrows the explanations without resolving them. Neither alternative decoder, nor any of nine windows across the sample and delay epochs, produced a thalamic AUC of 0.60 or more, so the weakness is not confined to the late-delay window or to the decoder fixed in the plan. Population size contributed: the AUC rose by about +0.017 per doubling of the units drawn from a session, and sessions with more qualifying units decoded better, yet whole populations (3 to 18 units) still gave cohort means below 0.60, and we did not extrapolate beyond them. The same pipeline decoded the instruction only modestly in left ALM [5, 4], where scores followed choice on incorrect trials. A thalamus-specific absence of instruction information is therefore not required to explain the thalamic result. These statements are exploratory, rest on seven animals per cohort, and do not show that the thalamic readout is valid or that no better decoder exists; the positive control was not recovered under its prespecified rule, which limits what it can support.

What the data can and cannot bound. In the simulation, adding a loss of 0.15 training SD (slightly more than the whole history-blind separation) to the observed scores produced a 95% interval excluding zero in 31.8% of datasets, and equivalence within ±0.10 training SD was essentially unattainable. This describes the detection of an additive shift on these scores, not the biology, and is not a power calculation for the original design, because scores and noise come from the same recordings. Behaviour is better bounded: accuracy among responded trials, averaged over instructions, differed by −0.008 (−0.050 to 0.034), excluding differences as large as the same-trial change in contralateral performance but not smaller instruction-specific effects. A small behavioural difference does not show that the neural state returned to baseline.

Same-trial effects and secondary findings. The thalamic suppression on the perturbed trial was smaller than reported for units near the centre of the thalamic region [8], and the agreement criterion was not met; unit selection, trial inclusion and the unrecorded laser onset may contribute, and the benchmark reuses the source recordings. Late-delay firing on the next trial was modestly higher after light. We regard this as an exploratory hypothesis: it was a descriptive secondary estimand, only 2 of 7 leave-one-animal-out intervals excluded zero, and the interval includes zero when incompletely observed windows are treated as missing. Rebound excitation at light offset has been described over hundreds of milliseconds in cortex [12], far shorter than the interval between trials, and a longer-lasting change in the circuit, made conceivable by the reciprocal ALM–thalamic loop [8], is untested; testing either would need recordings that follow recovery after the light.

Perturbation schedule. Light never followed light, and light trials were almost always three to six trials apart. No sequential assignment rule is documented; history and target were not independently assigned, and the control trials that follow no-light trials and those that follow light trials are reached by different paths through the sequence. This should be established before any causal reading of the contrast and before no-light trials are pooled as unperturbed controls. Restricting the history at *t*− 3 and *t*−4 left the primary estimate near zero but addresses only part of the difference: 40.6% of PN targets, and no PL target, had light three trials earlier, so if an effect outlasts one trial the contrast would combine it with this imbalance.

Relation to earlier work. Designs that pool no-light trials as controls implicitly assume that these trials are unaffected by a preceding perturbation [8, 13, 9]. Next-trial effects of ALM manipulations have been reported in a timing task [3], whereas a check across auditory and tactile delayed-response tasks found little association between a preceding manipulation and next-trial performance or pre-sample ALM firing [10]. That check concerned ALM pyramidal cells before the sample epoch, not late-delay thalamic activity.

Limitations. The cohort has seven animals, one with a single session, so inference rests on animal-level variation and an exact sign-flip test cannot return *p* < 0.016. The margin of ±0.10 training SD was a planning proposal without biological justification. Conditioning on a no-light target and matching trial *t* − 2 is necessary because light never follows light, but it restricts the comparison to trials reached by rules we cannot see. The laser waveform, actual onset and unit isolation quality are not recorded, thalamic location rests on a region label, and the files carry no per-trial observation intervals. Early-lick targets, about a quarter of scored targets, can contain licking in the measurement window. The investigation tested two alternative decoders and nine windows, not the space of possible readouts, and cannot separate instruction from choice on correct trials. The many secondary and sensitivity analyses are not adjusted for multiplicity. We found no independent dataset that we could use for validation (Supplementary Note 10), and a cohort recorded only in ALM could not independently confirm a thalamic effect.

Implications. For optogenetic experiments that pool no-light trials as controls, next-trial effects on population activity can be tested only with a readout whose sensitivity is established first, for instance by a positive control and a synthetic detectability analysis in the same recordings, with a margin and stability criterion fixed beforehand. Larger simultaneously recorded populations, a documented trial-sequence rule and a recorded laser waveform and onset would make the comparison more informative.

## Methods

### Dataset, cohort and analysis plan

This is a secondary analysis of public data; no new animal experiments were performed. We analysed the extracellular recordings in DANDI dandiset 000009, version 0.220126.1903 (DOI 10.48324/dandi.000009/0.220126.1903; licence CC-BY-4.0) [14], which accompany Guo et al. [8] and use the Neurodata Without Borders format [15]. The analysed stratum was fixed in advance: recording region labelled thalamus (left hemisphere), stimulation site left ALM, light trials with 1.5 mW at the delay epoch and galvo position (1.5, 2.5), and is_good=1. It comprised 40 sessions from 7 animals and 451 units (390 wide-spiking) in 13,417 trial rows. Other trials of the same sessions (other powers, positions or epochs) were never pooled with light or no-light trials. Recording location rested on the region label and unit coordinates, and no sub-nuclear criterion could be applied.

The analysis plan, which specified the cohort, primary endpoint, readout, inference and interpretation rules, was an internal protocol and not a public preregistration. It was fixed with a recorded hash before any history contrast, instruction axis, next-trial firing rate or next-trial behavioural comparison was computed. Earlier inspection of the files (structure, trial chronology, go-cue timing, unit coordinates, same-trial firing contrasts, and whether light followed light) was not used for any history contrast. Later dated entries of the protocol record deviations and additions made after results had been seen; analyses added after the corresponding result are labelled post hoc, and the exploratory investigation of the readout (below) was specified in a separate dated plan before it was run.

### Task, perturbation and trial histories

In the source task, head-fixed mice judged the position of a pole with their whiskers, held the instructed lick direction through a delay of about 1.3 s and licked left or right after an auditory go cue [8, 4]. The pole position is the instruction. ChR2 was expressed in parvalbumin-positive interneurons (PV-IRES-Cre × Ai32 mice [16, 17]) and light was delivered over the left ALM during the delay. The laser waveform and actual onset are not recorded in the files; we use pole withdrawal as the nominal onset.

A row was performed if it had a finite pole-withdrawal time and a lick-left or lick-right instruction. A history triple (*t* −2, *t* −1, *t*) comprised consecutive performed trials with start-to-start intervals of at most 30 s, a no-light target t, and a no-light trial *t* −2. Trial *t* − 1 was either a light trial (previous light, PL) or a no-light trial (previous no-light, PN). Targets of any outcome were kept. We did not adjust for the outcome, reward or timing of trial *t* −1, which may lie between the light and the next trial (the timing of early licks relative to the light is not established); these variables are reported descriptively.

### Measurement window, units and readout

The primary measurement window (W1) was the late delay, 0.65–1.25 s after pole withdrawal of the target trial, ending no later than the earliest recorded go cue; its length follows a published definition of the late-delay coding direction [9]. W1 is the window in which the readout is computed, not the endpoint. Units were wide-spiking putative thalamic neurons with a session mean of at least 1 spike/s in W1 over performed no-light trials (in the prespecified analysis this screen used the whole session, including held-out trials; the post hoc variant applies it within training partitions); a session needed at least three such units, and populations were never combined across sessions. Spikes are stored from each trial start up to an end that varies between trials and is not recorded as an observation interval (in the 9,910 trials with at least 200 stored spikes, the last stored spike lay 4.99–5.49 s after trial start). The prespecified rate calculation divided the spikes in a window by its nominal duration, so unrecorded time counted as silence; this affects W1 only in early-lick trials with a late pole withdrawal. A post hoc observed-window analysis treated windows extending beyond an empirical horizon of 5.25 s as missing and applied the rate floor within each training partition.

The instruction axis was fitted by cross-validation. Each session’s active segment was divided into *K* = 5 contiguous blocks [18]. Test targets were trials of one block whose two preceding trials lay in the same block; training trials came from the other blocks and lay more than two positions from the edges of the test block. The axis was trained on reference trials (no-light targets that follow a performed no-light trial) using the instruction label, after *z*-scoring each unit’s rate with training statistics. A unit’s weight was its difference of mean *z*-scores between instructions multiplied by max(0, 1 − 1/t²), with t the Welch statistic, and the weights were normalised. Held-out scores are expressed in training standard deviations (the pooled within-instruction SD of the training score) and are called instruction-associated activity: a readout of the instruction label, not a claim about a neural code. Discrimination was summarised by the area under the receiver-operating-characteristic curve (AUC).

### Primary endpoint and inference

For each session and class c, the instruction separation D_c_ is the mean held-out score for right instructions minus that for left instructions. The primary endpoint was the animal-level mean of the session contrast Δ = D_PL_ −D_PN_ (sessions with at least three trials in each class-by-instruction cell, weighted within animal by an effective sample size). The animal was the independent unit. The cohort estimate carries a *t*-interval with 6 degrees of freedom, a 90% interval for two one-sided equivalence tests [19, 20] and an exact sign-flip *p* value that treats the seven animal-level contrasts as independent and symmetric about zero under the null (smallest attainable value 0.016); intervals for individual animals come from a moving-block bootstrap [21]. These are nominal statements under an approximate sampling model, because the assignment of histories is not verified. The plan proposed an equivalence margin of ±0.10 training SD. Retaining this margin required a history-blind separation of at least 0.5 training SD before scores were linked to history labels. After linkage, the prespecified stability assessment used targets following no-light trials and required a mean held-out AUC of at least 0.60, with at least five animals at or above 0.55. Sixteen sensitivity analyses specified in the plan, and a negative control that applies the procedure to the sample epoch of trial *t* − 1 with its own axis, are summarised in the Supplement.

### Benchmark and secondary outcomes

In the same sessions, the firing rate of wide-spiking units with at least five light and five no-light trials was compared 20–120 ms after the nominal onset, by the animal-level ratio, the fraction of units lower on light trials and nominal unit-level Welch tests. Performance (correct among correct plus incorrect) was compared between light and no-light trials for each instruction. The source reports 25% of control for units within 0.4 mm of the centre of the thalamic region and measures 20–120 ms after the photostimulus onset [8]; we could not reconstruct its spatial criteria, the actual onset is not recorded here, and the same recordings are reused, so the comparison is directional and not an independent replication. The prespecified agreement criterion was the same direction with at least 85% of units lower on light trials. Next-trial firing rate (mean W1 rate of qualifying units), next-trial accuracy among responded trials, the early-lick and no-response fractions and the instruction-averaged projection offset were prespecified secondary estimands, interpreted descriptively and without adjustment for multiplicity.

### Exploratory investigation of the readout

After the primary result and its failed stability criterion were known, one bounded investigation was specified in a dated plan (frozen with a recorded hash before any of its analyses ran) and run without changing the primary endpoint, cohort or thresholds. Its purpose was to establish why the readout was weak, not to find a readout that reveals carryover; no history contrast was computed for any alternative readout. The plan disclosed earlier history-blind inspection of W1 and of two wider windows (0.30–1.25 s and 0–1.25 s) that are not among the nine analysed here (Supplementary Note 9). All steps used the same temporally blocked cross-validation and purge as the primary analysis, with coverage-aware rates and unit screening, normalisation and hyperparameters fitted only within training partitions, and were evaluated on targets that follow a no-light trial, with the animal as the unit (session AUC from at least five targets per instruction, then animal means).

We compared the existing projection (D0) with exactly two alternatives: L2-regularised logistic regression (D1; penalty selected from four values by nested temporally blocked validation within the training partition, with the unit screen, any population-size draw and the standardisation repeated within each inner training split) and linear discriminant analysis with analytic covariance shrinkage [22] (D2), both as implemented in scikit-learn [23]. Comparisons used the targets scored by all three decoders, and support differences are reported. Temporal decoding used nine windows fixed beforehand: three sample and three delay segments of 0.4 s, the whole sample and delay (0–1.2 s) and W1. For the population-size analysis, units were drawn at random within each session after the training screen (3, 5 or 8 units; 20 draws per fold), and AUC was related to size within sessions, never pooling neurons across sessions. Instruction and choice (defined for correct and incorrect responses only; no behaviour was inferred for early-lick or no-response trials) were compared using decoders trained on either label. As a positive control, the same pipeline was applied to left-ALM recordings of Ai32 × PV-Cre mice in the archive (7 animals), a recovery being defined beforehand as a mean W1 AUC of the projection of at least 0.60 with at least five animals at or above 0.55. A recovery would not validate the thalamic readout, which is a separate population.

Finally, a synthetic signal-injection analysis used the observed held-out scores, preserving animal and session structure, population sizes, temporal dependence and realised history composition. Class labels were permuted within blocks of 20 consecutive targets, a loss of separation from 0 to 0.30 training SD was added to previous-light targets, and the analysis was repeated for 2,000 draws per magnitude. The permutation breaks the pairing of history labels with scores within blocks but keeps between-block structure and any effect already present in the scores, so with no added loss the mean contrast was −0.015 training SD rather than zero. The permutation does not reproduce the full history sequence: the spacing of light trials and the imbalance of light at *t* −3 are not preserved. The simulation therefore describes, conditional on the observed scores and the injection model, how often an additive shift of known size would be detected on this score sequence; it is neither empirical evidence about carryover nor a design-based power calculation. A search for an independent dataset was bounded by criteria fixed beforehand.

### Software and reproducibility

Analyses used Python 3.12.0 (NumPy 2.5.5, SciPy 1.18.1, pandas 3.1.2, scikit-learn 1.9.1, h5py 3.16.0, pynwb 4.2.0) and matplotlib 3.11.2 for figures; random seeds were fixed. Code and text were prepared with AI assistance, described under Use of artificial intelligence. Every number in the text is generated from saved machine-readable outputs through two registries: the primary registry records the script, output file and field, format and file digest of each value, and the registry of the exploratory investigation records its output file and rendering (Supplementary Note 5). The SHA-256 digest of all 137 extracellular files matches that reported by the archive, including all files of the primary cohort.

## Data and code availability

The recordings are public: DANDI:000009, version 0.220126.1903, DOI 10.48324/dandi.000009/0.220126.1903, licence CC-BY-4.0 [14]. The analysis protocol and all code files are available at https://github.com/faraz-shamim/the-evolution-of-optogenetics.

## Ethics statement

No new animal experiments were performed, and no institutional approval was therefore sought for this secondary analysis of a public, openly licensed dataset. Animal procedures and their approvals for the source experiments are described in the source publication [8].

## Funding

Not funded.

## Competing interests

The authors declare no competing interests.

## Supplementary Notes

### Supplementary Note 1. Prespecified criteria

| No. | Criterion | Outcome |
|---|---|---|
| 1 | Region label, unit coordinates and cell-type labels present and consistent | Met; axis mapping of unit coordinates inferred |
| 2 | Chronology and pair rules verified in all included sessions | Met |
| 3 | Quality flags resolved | Resolved for is_good (finite pole withdrawal and an instruction label); unit isolation metrics not available |
| 4 | At least five animals with at least 40 eligible triples per class | Met by counts (six animals; one animal has 28 and 42) |
| 5 | Stability: mean held-out AUC at least 0.60 and at least five animals at or above 0.55 | Not met: mean 0.55, 4 animals (computed for trials after no-light trials only: mean 0.56, 4 animals; also not met in the four observed-window variants, Supplementary Note 7) |
| 6 | If the 95% interval of the negative control excluded zero, the primary results would be qualified | Condition not met: interval −0.279 to 0.122 (half-width 0.20; limited sensitivity) |

### Supplementary Note 2. Sensitivity analyses

**Table S1.**
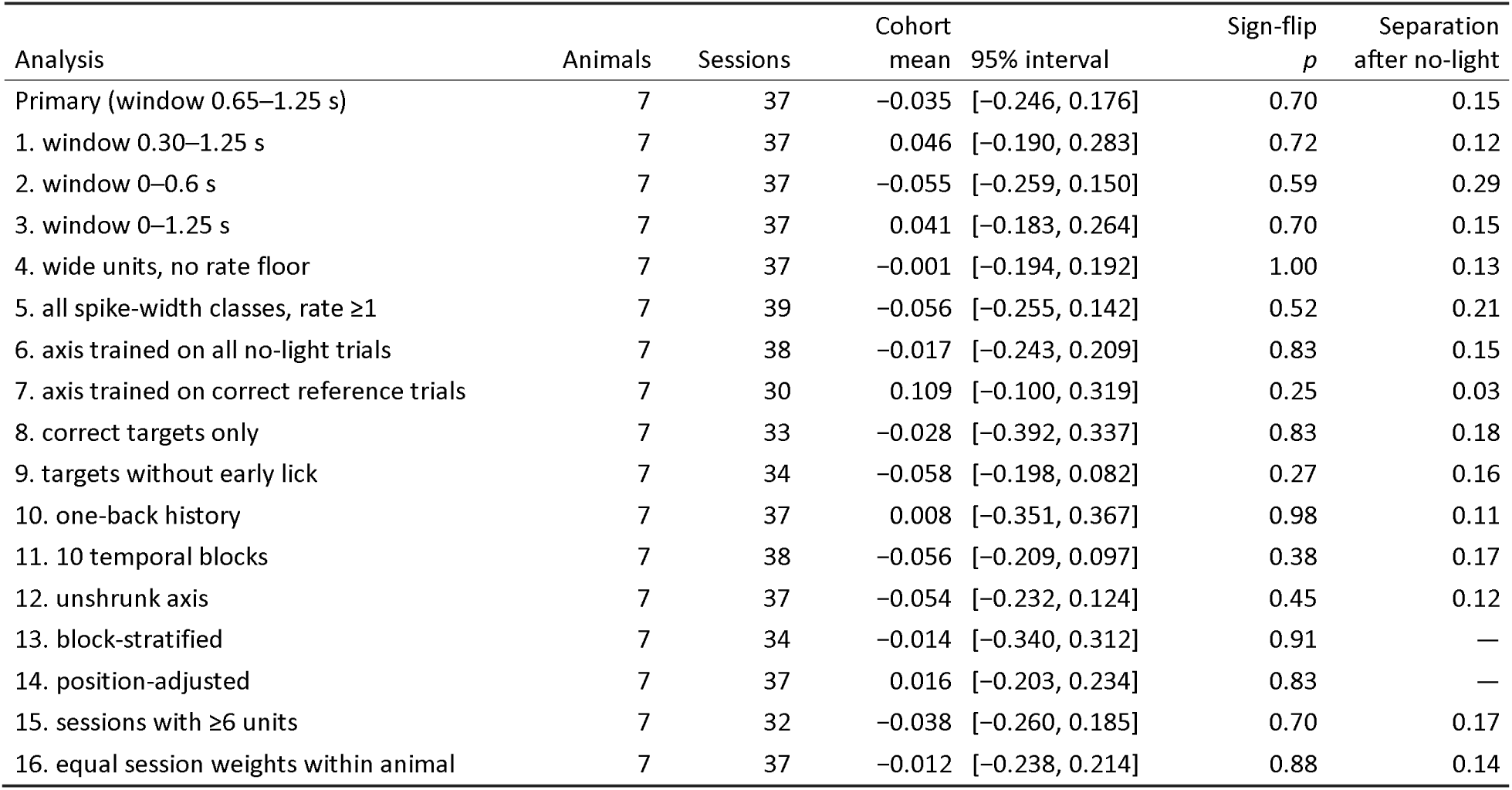
Prespecified sensitivity analyses of the primary contrast. Cohort mean of the contrast (previous light minus previous no-light, training SD) with its 95% *t*-interval and sign-flip *p* value, and the mean separation after no-light trials. A dash marks a quantity not computed for that analysis (separation for analyses 13 and 14). For analysis 13 the session count is that of its supported folds (Supplementary Note 6); for analysis 16 the session count and separation are derived from the saved session table of the primary analysis, which reproduces the saved cohort mean.

| Analysis | Animals | Sessions | Cohort mean | 95% interval | Sign-flip *p* | Separation after no-light |
|---|---|---|---|---|---|---|
| Primary (window 0.65–1.25 s) | 7 | 37 | −0.035 | [−0.246, 0.176] | 0.70 | 0.15 |
| 1. window 0.30–1.25 s | 7 | 37 | 0.046 | [−0.190, 0.283] | 0.72 | 0.12 |
| 2. window 0–0.6 s | 7 | 37 | −0.055 | [−0.259, 0.150] | 0.59 | 0.29 |
| 3. window 0–1.25 s | 7 | 37 | 0.041 | [−0.183, 0.264] | 0.70 | 0.15 |
| 4. wide units, no rate floor | 7 | 37 | −0.001 | [−0.194, 0.192] | 1.00 | 0.13 |
| 5. all spike-width classes, rate ≥1 | 7 | 39 | −0.056 | [−0.255, 0.142] | 0.52 | 0.21 |
| 6. axis trained on all no-light trials | 7 | 38 | −0.017 | [−0.243, 0.209] | 0.83 | 0.15 |
| 7. axis trained on correct reference trials | 7 | 30 | 0.109 | [−0.100, 0.319] | 0.25 | 0.03 |
| 8. correct targets only | 7 | 33 | −0.028 | [−0.392, 0.337] | 0.83 | 0.18 |
| 9. targets without early lick | 7 | 34 | −0.058 | [−0.198, 0.082] | 0.27 | 0.16 |
| 10. one-back history | 7 | 37 | 0.008 | [−0.351, 0.367] | 0.98 | 0.11 |
| 11. 10 temporal blocks | 7 | 38 | −0.056 | [−0.209, 0.097] | 0.38 | 0.17 |
| 12. unshrunk axis | 7 | 37 | −0.054 | [−0.232, 0.124] | 0.45 | 0.12 |
| 13. block-stratified | 7 | 34 | −0.014 | [−0.340, 0.312] | 0.91 | — |
| 14. position-adjusted | 7 | 37 | 0.016 | [−0.203, 0.234] | 0.83 | — |
| 15. sessions with ≥6 units | 7 | 32 | −0.038 | [−0.260, 0.185] | 0.70 | 0.17 |
| 16. equal session weights within animal | 7 | 37 | −0.012 | [−0.238, 0.214] | 0.88 | 0.14 |

The inverse-variance weighting specified in the protocol gave a mean of −0.107 (SE 0.070). The contrast in raw (unscaled) score units, specified as a secondary check on the scaling by the training SD, was −0.035 (animal-level 95% interval −0.247 to +0.178; descriptive). Table S1 lists the analyses. Three of them depart from the protocol. Analysis 16 uses equal session weights within animal, and the inverse-variance estimate was computed separately. Analysis 10 (one-back history) still requires a performed contiguous trial *t* − 2 and excludes other-light history. Analysis 14 adjusts for position pooled over history class within session and instruction, whereas the protocol specified adjustment by instruction and class. Two further analyses follow the protocol but need a comment. Analysis 13 uses fewer folds and sessions because it requires at least three targets in every class-by-instruction cell within a block (118 folds, 34 sessions; Supplementary Note 6), and analysis 7 trains the axis on correct reference trials only. None of these is a primary result. Table S2 gives the leave-one-animal-out analysis (Supplementary Note 3).

### Supplementary Note 3. Leave-one-animal-out analysis

**Table S2.** Primary contrast with each animal left out in turn. Cohort mean of the remaining six animals and its 95% interval.

| Animal left out | Cohort mean of remaining six | 95% interval |
|---|---|---|
| A1 | −0.062 | [−0.311, 0.187] |
| A2 | −0.093 | [−0.286, 0.100] |
| A3 | −0.027 | [−0.288, 0.234] |
| A4 | 0.001 | [−0.238, 0.239] |
| A5 | 0.010 | [−0.212, 0.233] |
| A6 | −0.013 | [−0.265, 0.240] |
| A7 | −0.061 | [−0.310, 0.189] |

### Supplementary Note 4. Departures from the protocol and post hoc analyses

The prespecified primary analysis was not changed after the data were examined. Sensitivity analysis 16 was implemented with equal session weights within animal instead of the inverse-variance animal weights of the protocol; the inverse-variance estimate was computed separately.

The following analyses were added after the primary result for the relevant outcome was available and are exploratory: the block-stratified and session-mean estimators of the rate difference, the leave-one-animal-out series for the rate difference, the time course of the rate difference, the benchmark in a window shifted by 72 ms, per-animal same-trial time courses, and exact sign-flip *p* values for the rate and behaviour comparisons.

The following post hoc analyses were added after the history labels had been linked to the scores: the successor flow and the history tables at *t* − 3 and *t* − 4; lag-matched variants of the primary contrast; summaries of the readout for trials after no-light trials only, other than the prespecified stability criterion (defined in the protocol for those trials and evaluated after the history-blind assessment); instruction-specific behavioural intervals and the share correct among all performed targets; early-lick denominators; fold-support counts; and the outcome-restricted same-trial benchmark. Further post hoc analyses are the observed-window analysis with training-only unit selection (Supplementary Note 7), the bootstrap support and block-length sensitivity (Supplementary Note 8), the same-row comparison for the block-stratified analysis, outcome-restricted readout quality and rate difference, checks of recorded timing, a stricter observation horizon of 4.98 s, the offset and its support relative to the prespecified analysis for every variant, and the rate difference in two further windows under both rate calculations. The prespecified protocol and its dated amendments are provided with the analysis code.

### Supplementary Note 5. Bootstrap, random streams and result registry

Moving-block bootstrap. Intervals for individual animals come from a moving-block bootstrap within sessions [21]. Each resample draws blocks of 10 consecutive scored targets, with block starts drawn uniformly from all admissible positions of the scored sequence of a session, until the number of scored targets of the session is reached. Blocks of 10 span a median of 18 trial positions. There were 2,000 resamples. Scores, axes and class labels are held fixed. All 38 scored sessions are resampled, including one that does not contribute to the observed contrast and re-enters in 12 of 2,000 resamples of a separate diagnostic stream. In every draw the minimum of three targets per class-by-instruction cell is reapplied, so a draw that starts from the sessions of the contrast can retain fewer of them. Each analysis uses its own random stream, so the limits of two analyses of the same population differ by Monte Carlo variation, which is not confined to the third decimal; the stream and population behind each interval, the size of this variation and the sensitivity to block length and to the session set are given in Supplementary Note 8 (Table S7). Intervals are the 2.5th and 97.5th percentiles of the resampled animal contrasts. The inverse-variance estimate weights each animal by the inverse of its bootstrap variance, and its standard error is that of the weighted mean given those weights; it does not include between-animal variation.

Result registries. Every result number in the text is generated from a saved output through one of two registries. The primary registry (682 quantities) records for each value the script, the output file, the field, its format and the file hash at registration. The registry of the exploratory investigation (2,008 quantities) records the output file and the rendered text of each value, and one registration script selects the rows and fields from the saved summaries. Numbers in the tables are written by scripts directly from saved outputs and are not in either registry. The registries, the outputs and the scripts accompany this manuscript.

File integrity. The SHA-256 digest of each archive file used was compared with the digest reported by the archive (Methods). The pinned asset list is provided with the code.

### Supplementary Note 6. Successor flow, history and lag-matched contrasts (post hoc)

**Table S3.**
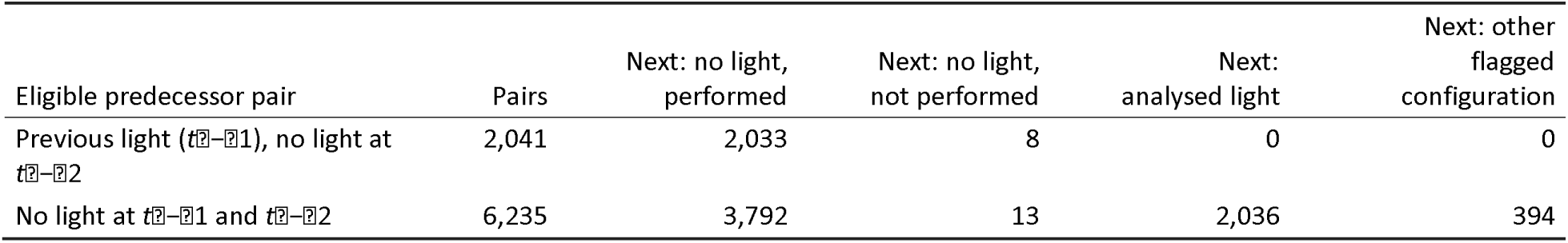
Trials that followed the eligible predecessor pairs, before conditioning on the target. Eligible pairs are performed trials (*t* − 2, *t* − 1) with no light at *t* − 2, consecutive identifiers and start-to-start intervals of at most 30 s, both from *t* − 2 to *t* − 1 and from *t* − 1 to the trial that followed. Rows count the trial that followed.

| Eligible predecessor pair | Pairs | Next: no light, performed | Next: no light, not performed | Next: analysed light | Next: other flagged configuration |
|---|---|---|---|---|---|
| Previous light (*t* − 1), no light at *t* − 2 | 2,041 | 2,033 | 8 | 0 | 0 |
| No light at *t* − 1 and *t* − 2 | 6,235 | 3,792 | 13 | 2,036 | 394 |

Table S3 gives the successor flow and Table S4 the history at *t* − 3 and *t* − 4. Table S5 repeats the primary contrast with restrictions on the histories; the class to which each applies is named in its row. Here and in Table S4, “no light” means a row recorded as a no-stimulus trial, and “other flagged” means any other flagged configuration. Row 2 restricts the no-light-history class only (no previous-light target has light at *t* − 3). Row 3 requires a performed no-light trial at *t* − 3 in both classes and so also removes previous-light targets whose *t* − 3 trial was not a performed no-light trial (1,664 to 1,659 targets, all 37 sessions retained). Rows 4 and 5 also restrict *t* − 4 and apply to both classes, which removes previous-light targets with light or an unperformed trial at *t* − 4 (1,664 to 1,241 and 1,205 targets). Rows 6 to 8 restrict the no-light-history class only; sessions without all four cells are dropped, which is why the previous-light counts of rows 7 and 8 are smaller. The held-out scores of the primary analysis came from 177 folds in 38 sessions; the block-stratified analysis used 118 folds from 34 sessions.

**Table S4.**
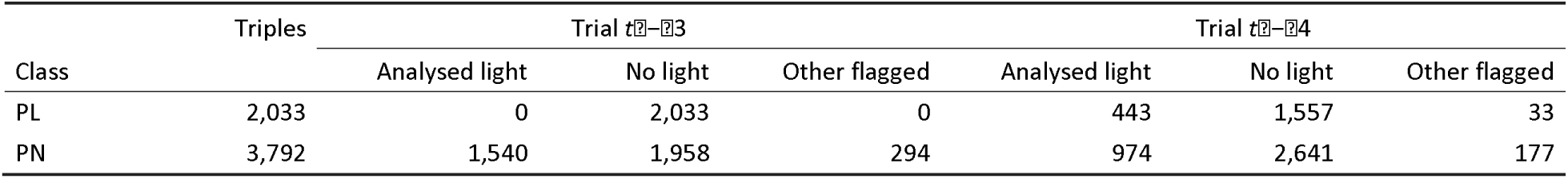
History of the valid triples at *t* − 3 and *t* − 4. Counts of triples by class (PL, previous light; PN, previous no-light) and by the status of the trial three and four rows before the target. The target is always a no-light trial, and *t* − 2 is a no-light trial by construction.

|  | Triples | Trial *t* – 3 |  |  | Trial *t* – 4 |  |  |
| Class |  | Analysed light | No light | Other flagged | Analysed light | No light | Other flagged |
|---|---|---|---|---|---|---|---|
| PL | 2,033 | 0 | 2,033 | 0 | 443 | 1,557 | 33 |
| PN | 3,792 | 1,540 | 1,958 | 294 | 974 | 2,641 | 177 |

**Table S5.**
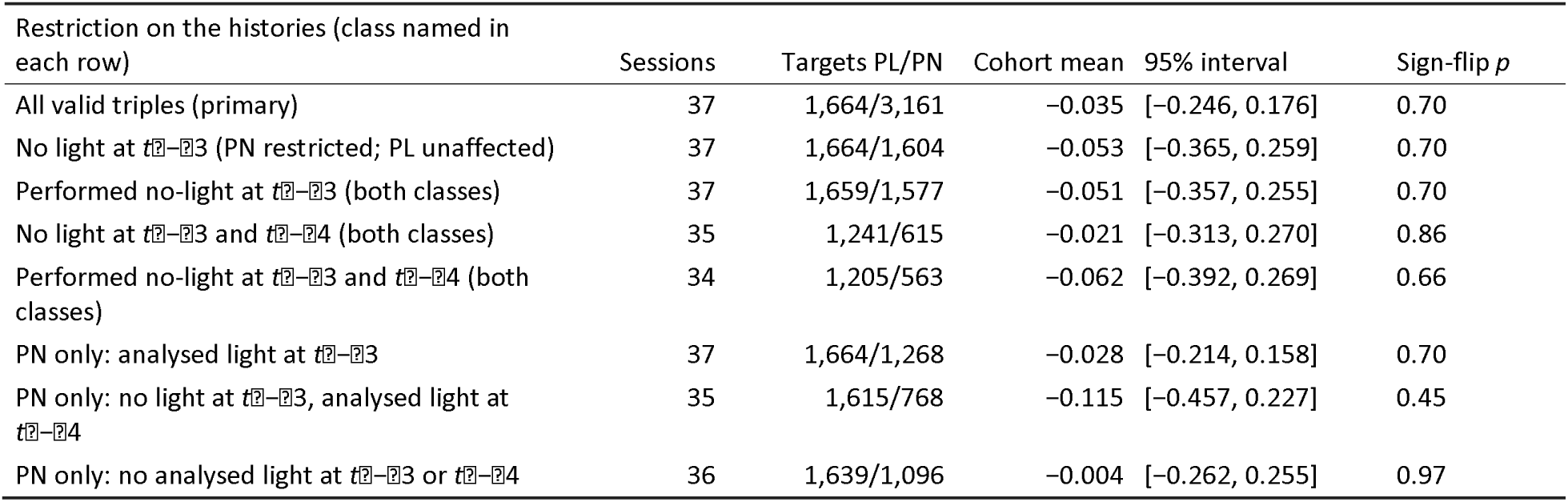
Primary contrast with restrictions on the earlier history (post hoc). Counts are PL/PN targets; contrast in training SD with 95% interval.

### Supplementary Note 7. Observed-window analysis (post hoc)

**Table S6.** Prespecified and observed-window analyses of the primary endpoint. Cohort contrast (previous light minus previous no-light, training SD), AUC for trials after a no-light trial (animals at or above 0.55 of 7) and negative control for the prespecified analysis and for the post hoc variants that treat windows beyond the observation horizon as missing and select units within the training partition. The scored-target column counts all history-blind scored targets of the 38 scored sessions; the class counts, contrast and separation use the sessions with at least three targets in each class-by-instruction cell (37 in the prespecified analysis). The offset is the instruction-averaged difference.

| Specification | Scored targets | Targets PL/PN | Cohort mean (95% interval) | AUC after no-light (animals ≥0.55) | Separation after no-light | Negative control (95% interval) | Offset (95% interval) |
|---|---|---|---|---|---|---|---|
| Prespecified analysis (primary) | 4,847 | 1,664/3,161 | −0.035 [−0.246, 0.176] | 0.56 (4/7) | 0.15 | −0.078 [−0.279, 0.122] | 0.062 [0.002, 0.122] |
| Windows beyond the 5.25 s observation horizon treated as missing | 4,833 | 1,663/3,149 | −0.025 [−0.218, 0.168] | 0.56 (4/7) | 0.14 | −0.078 [−0.279, 0.122] | 0.066 [0.0004, 0.131] |
| Rate floor applied within the training partition | 4,847 | 1,664/3,161 | −0.027 [−0.240, 0.186] | 0.56 (4/7) | 0.15 | −0.067 [−0.269, 0.136] | 0.056 [−0.005, 0.118] |
| Both changes (observed-window analysis) | 4,833 | 1,663/3,149 | −0.016 [−0.213, 0.181] | 0.56 (4/7) | 0.14 | −0.067 [−0.269, 0.136] | 0.060 [−0.006, 0.126] |
| Both changes, stricter horizon (4.98 s) | 4,825 | 1,663/3,141 | −0.032 [−0.194, 0.129] | 0.56 (4/7) | 0.14 | −0.067 [−0.269, 0.136] | 0.080 [0.019, 0.140] |

Table S6 lists the five variants: the prespecified analysis and four observed-window variants, the last of which uses a stricter observation horizon of 4.98 s, just below the earliest last stored spike among the 9,910 trials with at least 200 spikes (Methods). The observed-window analysis treats windows that do not lie completely within the first 5.25 s after the trial start as missing and applies the rate floor within each training partition (Methods). The prespecified analysis has 11 previous-light and 24 previous-no-light valid targets, 40 candidate reference trials (no-light trials after a performed no-light trial, across the cohort) and 56 performed no-light trials with unrecorded W1 windows, all of them early-lick trials. For the same-trial benchmark window, the corresponding counts were 4 and 15 targets, 10 light trials and 28 no-light trials. With the observation-horizon rule, the benchmark ratio was 0.55 with 324 of 390 units lower (animal mean 0.58, 0.41–0.76).

Scored targets were 4,847 in the prespecified analysis, 4,833 with the observation-horizon rule, 4,847 with training-only unit selection, 4,833 with both and 4,825 with the stricter horizon; training-only unit selection alone keeps the targets of the prespecified analysis. Relative to the prespecified analysis, the observation-horizon rule drops 32 scored targets and adds 18 (one fold can be scored once unrecorded training trials are set aside), leaving 4,815 shared; the stricter horizon drops 40 and adds 18 (4,807 shared). The rate difference in the 0.30–1.25 s window was 0.21 (0.05 to 0.37) with the prespecified rate calculation and 0.23 (0.05 to 0.40) with windows beyond the empirical 5.25 s horizon treated as missing, and in the 0–0.6 s window 0.18 (−0.05 to 0.41) and 0.19 (−0.02 to 0.39). The unit counts per session reported with the analysis code are availability counts of wide-spiking units before fitting for the training-selection variants, not the number of units fitted in a fold. Per-fold cell counts, per-session coverage counts and the stored-interval check are provided with the analysis code.

### Supplementary Note 8. Bootstrap support and block length (post hoc)

**Table S7.**
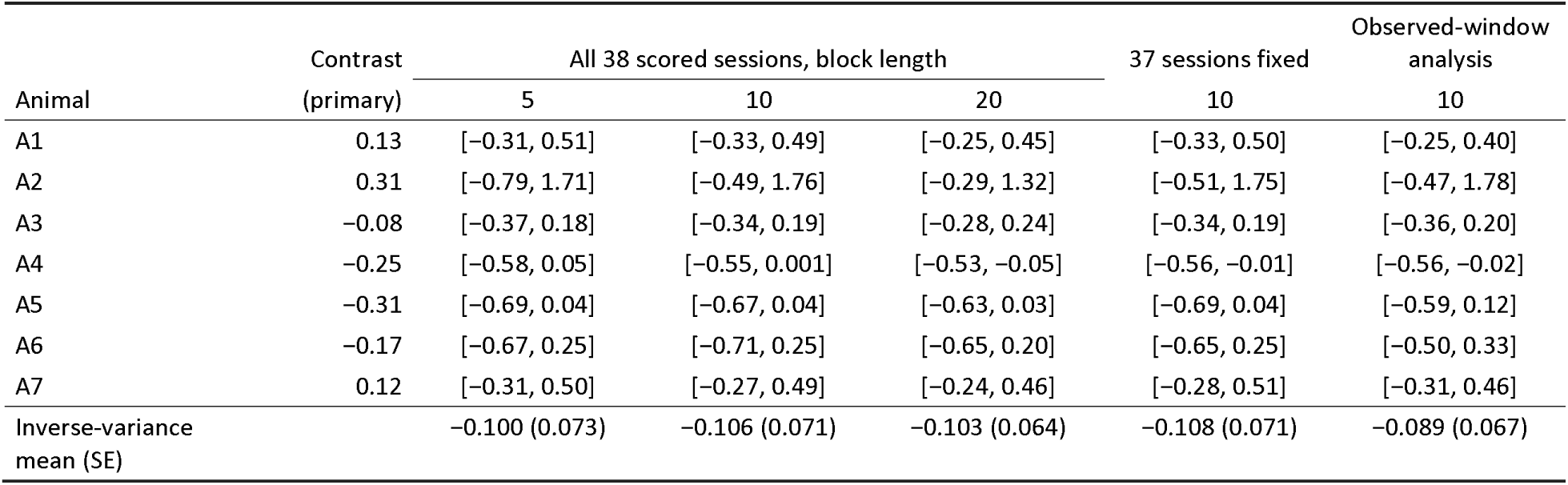
Bootstrap 95% intervals of the animal contrasts. Blocks of 5, 10 and 20 consecutive scored targets, with all 38 scored sessions resampled or with only the 37 sessions of the contrast as input (the minimum of three targets per cell is reapplied within every draw, so a draw can retain fewer than 37), and with the observed-window analysis. Each column uses its own random stream; the intervals of Table 1 are those of the primary analysis, whose stream differs from that of the 38-session, block-10 column drawn here for the same population (see the text below).

|  | Contrast | All 38 scored sessions, block length |  |  | 37 sessions fixed | Observed-window analysis |
| Animal | (primary) | 5 | 10 | 20 | 10 | 10 |
|---|---|---|---|---|---|---|
| A1 | 0.13 | [−0.31, 0.51] | [−0.33, 0.49] | [−0.25, 0.45] | [−0.33, 0.50] | [−0.25, 0.40] |
| A2 | 0.31 | [−0.79, 1.71] | [−0.49, 1.76] | [−0.29, 1.32] | [−0.51, 1.75] | [−0.47, 1.78] |
| A3 | −0.08 | [−0.37, 0.18] | [−0.34, 0.19] | [−0.28, 0.24] | [−0.34, 0.19] | [−0.36, 0.20] |
| A4 | −0.25 | [−0.58, 0.05] | [−0.55, 0.001] | [−0.53, −0.05] | [−0.56, −0.01] | [−0.56, −0.02] |
| A5 | −0.31 | [−0.69, 0.04] | [−0.67, 0.04] | [−0.63, 0.03] | [−0.69, 0.04] | [−0.59, 0.12] |
| A6 | −0.17 | [−0.67, 0.25] | [−0.71, 0.25] | [−0.65, 0.20] | [−0.65, 0.25] | [−0.50, 0.33] |
| A7 | 0.12 | [−0.31, 0.50] | [−0.27, 0.49] | [−0.24, 0.46] | [−0.28, 0.51] | [−0.31, 0.46] |
| Inverse-variance mean (SE) |  | −0.100 (0.073) | −0.106 (0.071) | −0.103 (0.064) | −0.108 (0.071) | −0.089 (0.067) |

Ten consecutive scored targets span a median of 18 trial positions (95th percentile 29, maximum 168).

#### Population and random stream of each interval

The intervals of Table 1 are the 2.5th and 97.5th percentiles of 2,000 moving-block resamples (blocks of 10) of all 38 scored sessions, drawn with the random stream of the primary analysis (seed 20,261,215). The 38-session, block-10 column of Table S7 resamples the same sessions, from identical saved scores, with the same block length and number of draws, and a different stream (seed 20,261,325); the 37-session column uses only the sessions of the contrast and a third stream (seed 20,261,375), and every other column has its own stream. Each of these sets of limits was regenerated exactly from the saved scores (largest absolute difference 0). The differences between Table 1 and the 38-session, block-10 column therefore arise from the random draws alone: the upper limit of A4 is −0.004 in Table 1 and 0.001 in Table S7, and the lower limit of A2 is −0.51 and −0.49.

#### Monte Carlo variation

To size this variation, the 38-session, block-10 bootstrap was repeated with 40 further independent streams of 2,000 draws each, and the 37-session bootstrap likewise. In the 38-session streams the upper limit of A4 had a mean of 0.006 (SD 0.010; range −0.020 to 0.028) and was below zero in 11 of 40 streams; in the 37-session streams the mean was 0.007 (SD 0.009) with 9 of 40 below zero. The lower limit of A2 had a mean of −0.486 (SD 0.026; range −0.529 to −0.430) in the 38-session streams and −0.493 (SD 0.022) in the 37-session streams. Across the seven animals, the SD of a limit between streams was 0.006 to 0.035. With 20,000 draws the 38-session limits were 0.009 (A4, upper) and −0.500 (A2, lower). Whether the interval of A4 contains zero therefore depends on the stream, its upper limit lying close to zero, and we draw no inference from it; the intervals of individual animals are descriptive and carry Monte Carlo variation of this size in addition to the sampling uncertainty they describe. Table 1 and Table S7 are both retained. The per-stream limits and their summary are provided with the analysis code.

### Supplementary Note 9. Exploratory investigation of the readout

#### Specification

The investigation was specified in a dated plan after the primary result and its failed stability criterion were known and before any of its analyses were run; the plan was frozen with a recorded hash, and the protocol record notes it as a separate, exploratory stage. The plan disclosed that earlier history-blind diagnostics had examined W1, two wider windows (0.30–1.25 s and 0–1.25 s) and, as the plan records, a third alternative window, together with univariate selectivity for instruction and choice, and that these informed nothing in the plan except that the two wider windows had been seen. The nine windows were then defined from the epoch structure, not from any decoding result (plan identifiers SMP1–SMP3, DLY1–DLY3, SMP_ALL, DLY_ALL and W1; Table S8). W1 is the only one of the earlier windows in this set: the 0.30–1.25 s and 0–1.25 s windows are not among the nine, and the whole-delay window DLY_ALL spans 0–1.2 s, not 0–1.25 s. The two wider windows are reported separately, as prespecified sensitivity analyses 1 and 3 of the primary contrast (Table S1; Fig. 3D): the contrast was 0.046 (−0.190 to 0.283; separation after no-light trials 0.12) in 0.30–1.25 s and 0.041 (−0.183 to 0.264; separation 0.15) in 0–1.25 s. The earlier diagnostics gave cross-fitted AUCs of 0.527 to 0.564 across all their variants (the plan records this range); no window-specific AUC of these two windows was saved from them. One deviation was recorded: the instruction-versus-choice comparison, specified for the thalamus, was extended to the left-ALM cohort after the prespecified positive control was not recovered.

#### Decoders

D0 is the readout of the primary analysis in its coverage-aware, training-only-screen form (reproduced exactly from the saved scores before the investigation began). D1 is L2-regularised logistic regression with balanced class weights and a penalty chosen from *C*⍰⍰⍰{0.01,⍰0.1,⍰1,⍰10} by nested temporally blocked validation (four inner blocks, purge of two trials, log-loss, ties resolved to the smaller penalty). D2 is linear discriminant analysis with automatic covariance shrinkage and equal priors. D1 and D2 scores were divided by the pooled within-instruction SD of the training scores, as for D0. Within the training partition of each fold, units were screened and *z*-scored; for D1 the unit screen, any population-size draw and the standardisation were repeated within each of the four inner training splits used to select the penalty. A first implementation of D1 applied the screen to the whole training partition before the inner validation; this was corrected, all D1 analyses were repeated and the deviation is recorded with the analysis code. D1 selected the strongest penalty of its grid in 78% of folds in W1 (56 to 78% across the nine windows), with a median of 10 units per fold (range 3–18); this is descriptive. In the whole delay, D1 minus D0 was +0.014 (+0.011 to +0.018) and D2 minus D0 +0.020 (+0.009 to +0.031), paired animal-level intervals below the improvement criterion of 0.03. Evaluation sets were the targets after a no-light trial (primary for this investigation) and, for comparison, all targets. Table S8 gives the cohort means for all nine windows and three decoders.

**Table S8.**
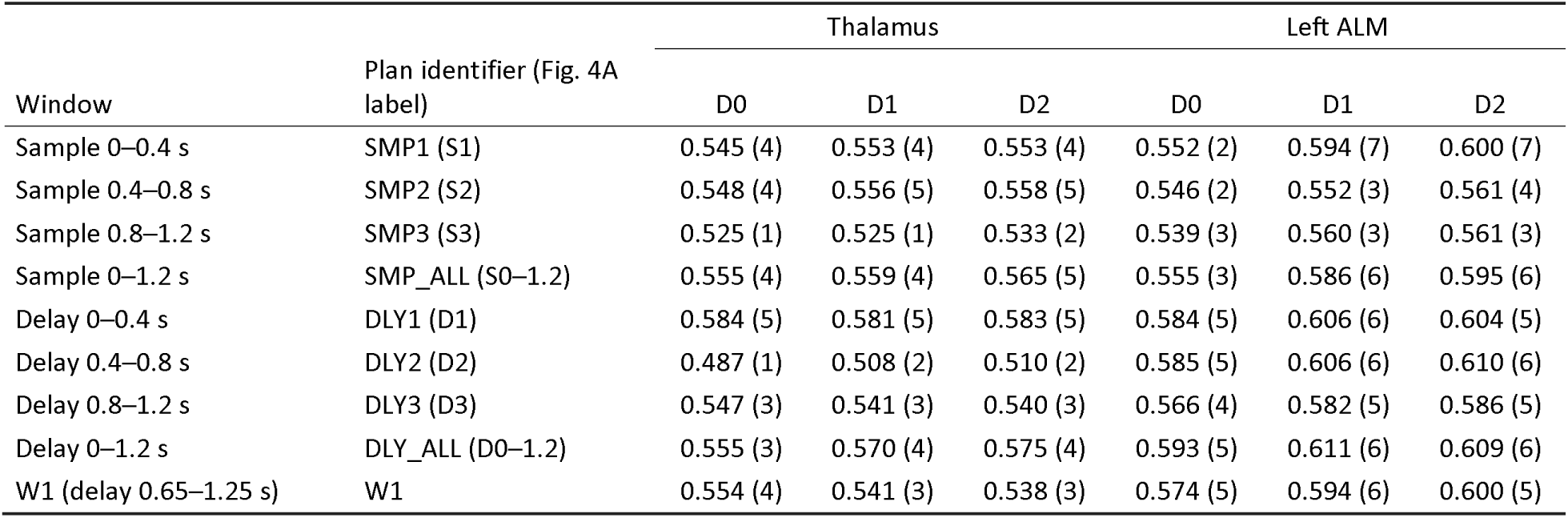
Held-out AUC by window and decoder. Cohort mean AUC (number of animals at or above 0.55 of 7) for targets after a no-light trial that all three decoders scored. The plan identifier of each window is given with its label in Fig. 4A in parentheses: SMP1–SMP3 and DLY1–DLY3 are consecutive 0.4 s segments of the sample epoch (from pole entry) and the delay epoch (from pole withdrawal), SMP_ALL and DLY_ALL span 0–1.2 s of the same epochs, and W1 is the late-delay measurement window. The windows 0.30–1.25 s and 0–1.25 s are not part of this set (Supplementary Note 9).

|  |  | Thalamus |  |  | Left ALM |  |  |
| Window | Plan identifier (Fig. 4A label) | D0 | D1 | D2 | D0 | D1 | D2 |
|---|---|---|---|---|---|---|---|
| Sample 0–0.4 s | SMP1 (S1) | 0.545 (4) | 0.553 (4) | 0.553 (4) | 0.552 (2) | 0.594 (7) | 0.600 (7) |
| Sample 0.4–0.8 s | SMP2 (S2) | 0.548 (4) | 0.556 (5) | 0.558 (5) | 0.546 (2) | 0.552 (3) | 0.561 (4) |
| Sample 0.8–1.2 s | SMP3 (S3) | 0.525 (1) | 0.525 (1) | 0.533 (2) | 0.539 (3) | 0.560 (3) | 0.561 (3) |
| Sample 0–1.2 s | SMP_ALL (S0–1.2) | 0.555 (4) | 0.559 (4) | 0.565 (5) | 0.555 (3) | 0.586 (6) | 0.595 (6) |
| Delay 0–0.4 s | DLY1 (D1) | 0.584 (5) | 0.581 (5) | 0.583 (5) | 0.584 (5) | 0.606 (6) | 0.604 (5) |
| Delay 0.4–0.8 s | DLY2 (D2) | 0.487 (1) | 0.508 (2) | 0.510 (2) | 0.585 (5) | 0.606 (6) | 0.610 (6) |
| Delay 0.8–1.2 s | DLY3 (D3) | 0.547 (3) | 0.541 (3) | 0.540 (3) | 0.566 (4) | 0.582 (5) | 0.586 (5) |
| Delay 0–1.2 s | DLY_ALL (D0–1.2) | 0.555 (3) | 0.570 (4) | 0.575 (4) | 0.593 (5) | 0.611 (6) | 0.609 (6) |
| W1 (delay 0.65–1.25 s) | W1 | 0.554 (4) | 0.541 (3) | 0.538 (3) | 0.574 (5) | 0.594 (6) | 0.600 (5) |

#### Decision rules and outcome

Scenario A (a more reliable readout, reported as exploratory and never promoted to primary) required a candidate decoder and window to reach a mean AUC of at least 0.60 with at least five of seven animals at or above 0.55 and to improve on the projection by at least 0.03 with a paired animal-level interval excluding zero. None of 18 candidates met the first criterion (0 candidates) or the second (0). The weak-throughout reading (no window with a cohort mean of 0.60 or more) was yes; the temporal-shift reading was no. The outcome is the all-readouts-weak scenario: no alternative readout was reliable enough to replace the primary one.

#### Population size

For windows W1, SMP_ALL and DLY_ALL and all three decoders, *m*⍰⍰⍰{3,⍰5,⍰8} units were drawn without replacement from the units kept by the training-only screen, 20 independent draws per session, fold and size, and a session’s AUC at size *m* was the mean, over its valid draws, of the AUC of the pooled held-out predictions of a draw (a draw is valid when each instruction has at least five held-out targets); neurons were never pooled across sessions. A session was short at size *m* if it could not supply *m* kept units in every scored fold, and was usable if it was not short and had at least one valid draw. For W1 in the thalamic cohort, 40 sessions were attempted; 37, 33 and 25 were usable at *m* = 3, 5 and 8 (12 short at *m* = 8), and for D0 733 of 740, 659 of 660 and 500 of 500 possible session-draw AUCs were valid. 25 sessions from 6 animals were usable at all sizes and form the comparison in Table S9. In left ALM, 29 sessions were attempted and 28, 23 and 18 were usable at *m* = 3, 5 and 8 (6 animals in the comparison). The within-session effect is the ordinary least-squares slope of session AUC on log_2_ *m*, averaged within animals and then across animals (95% *t*-interval). Mean slopes were positive in every decoder–window combination, from +0.012 to +0.022 in the thalamus (intervals excluding zero in 6 of 9) and from +0.007 to +0.041 in left ALM (7 of 9); the highest cohort mean with all units was 0.590 in the thalamus and 0.647 in left ALM, in the sessions that entered all sizes. Between sessions, the Spearman correlation of the AUC with the number of qualifying units (W1, logistic regression) was +0.39 (+0.14 to +0.64) across all sessions, +0.18 (−0.01 to +0.40) after centring within animal, and +0.79 across the seven animal means (descriptive); the intervals are animal-cluster bootstrap intervals. These sessions are those with the larger populations, and the sizes are those observed (at most 18 qualifying units per session in the thalamus); the AUC at larger sizes is not inferred.

**Table S9.** Held-out AUC against the number of units drawn within each session. Cohort mean AUC (animal means of session AUCs averaged over 20 random draws per fold) for 3, 5 and 8 units and for all units, on the sessions that provide at least eight qualifying units in every fold, and the within-session slope per doubling of the number of units (animal-level mean, 95% interval).

| Cohort | Window | Decoder | Sessions | 3 units | 5 units | 8 units | All units | Slope per doubling (95% interval) |
|---|---|---|---|---|---|---|---|---|
| Thalamus | W1 | D0 | 25 | 0.526 | 0.532 | 0.545 | 0.558 | 0.014 [−0.001, 0.028] |
| Thalamus | W1 | D1 | 25 | 0.525 | 0.540 | 0.550 | 0.564 | 0.017 [0.008, 0.027] |
| Thalamus | W1 | D2 | 25 | 0.524 | 0.539 | 0.548 | 0.558 | 0.017 [0.008, 0.026] |
| Thalamus | Sample 0–1.2 s | D0 | 25 | 0.531 | 0.536 | 0.553 | 0.569 | 0.016 [0.004, 0.028] |
| Thalamus | Sample 0–1.2 s | D1 | 25 | 0.532 | 0.541 | 0.559 | 0.576 | 0.019 [0.002, 0.035] |
| Thalamus | Sample 0–1.2 s | D2 | 25 | 0.533 | 0.544 | 0.562 | 0.584 | 0.021 [0.007, 0.035] |
| Thalamus | Delay 0–1.2 s | D0 | 25 | 0.535 | 0.548 | 0.552 | 0.558 | 0.012 [−0.008, 0.031] |
| Thalamus | Delay 0–1.2 s | D1 | 25 | 0.535 | 0.555 | 0.562 | 0.582 | 0.019 [−0.002, 0.040] |
| Thalamus | Delay 0–1.2 s | D2 | 25 | 0.537 | 0.557 | 0.568 | 0.590 | 0.022 [0.005, 0.039] |
| Left ALM | W1 | D0 | 18 | 0.553 | 0.563 | 0.578 | 0.594 | 0.018 [0.001, 0.034] |
| Left ALM | W1 | D1 | 18 | 0.558 | 0.575 | 0.596 | 0.623 | 0.027 [0.014, 0.040] |
| Left ALM | W1 | D2 | 18 | 0.558 | 0.576 | 0.598 | 0.630 | 0.028 [0.010, 0.046] |
| Left ALM | Sample 0–1.2 s | D0 | 18 | 0.510 | 0.516 | 0.520 | 0.517 | 0.007 [−0.010, 0.024] |
| Left ALM | Sample 0–1.2 s | D1 | 18 | 0.515 | 0.522 | 0.533 | 0.542 | 0.012 [−0.005, 0.030] |
| Left ALM | Sample 0–1.2 s | D2 | 18 | 0.517 | 0.528 | 0.545 | 0.560 | 0.020 [0.008, 0.031] |
| Left ALM | Delay 0–1.2 s | D0 | 18 | 0.557 | 0.574 | 0.590 | 0.614 | 0.024 [0.007, 0.040] |
| Left ALM | Delay 0–1.2 s | D1 | 18 | 0.554 | 0.580 | 0.602 | 0.638 | 0.034 [0.023, 0.046] |
| Left ALM | Delay 0–1.2 s | D2 | 18 | 0.553 | 0.584 | 0.611 | 0.647 | 0.041 [0.024, 0.058] |

#### Instruction and choice

Table S10 gives the AUCs for the two labels in W1 and the whole delay. On incorrect targets the instruction label is the opposite of the choice label, so an AUC below 0.5 for the instruction label indicates that the scores follow the choice. The four label comparisons are cohort means of animal AUCs, each the target-count-weighted mean of the session AUCs of that animal; the AUCs on correct and incorrect targets pool the scores over the sessions of an animal.

**Table S10.** Instruction and choice (correct and incorrect trials only). AUC of the projection (D0) for the instruction and choice labels with decoders trained on either label, and for the instruction label on correct and incorrect targets separately (pooled over the sessions of an animal). Sessions, or for the pooled rows animals, with fewer than five targets per instruction were not scored.

| Cohort | Window | Quantity (projection, D0) | Animals | AUC (95% interval) |
|---|---|---|---|---|
| Thalamus | W1 | Instruction-trained, instruction label | 7 | 0.567 [0.519, 0.615] |
| Thalamus | W1 | Instruction-trained, choice label | 7 | 0.557 [0.494, 0.620] |
| Thalamus | W1 | Choice-trained, choice label | 7 | 0.506 [0.417, 0.596] |
| Thalamus | W1 | Choice-trained, instruction label | 7 | 0.538 [0.483, 0.593] |
| Thalamus | W1 | Instruction-trained: instruction label, correct targets | 7 | 0.584 [0.507, 0.662] |
| Thalamus | W1 | Instruction-trained: instruction label, incorrect targets | 6 | 0.536 [0.479, 0.593] |
| Thalamus | Delay 0–1.2 s | Instruction-trained, instruction label | 7 | 0.567 [0.510, 0.623] |
| Thalamus | Delay 0–1.2 s | Instruction-trained, choice label | 6 | 0.531 [0.475, 0.588] |
| Thalamus | Delay 0–1.2 s | Choice-trained, choice label | 6 | 0.526 [0.460, 0.592] |
| Thalamus | Delay 0–1.2 s | Choice-trained, instruction label | 7 | 0.524 [0.457, 0.591] |
| Thalamus | Delay 0–1.2 s | Instruction-trained: instruction label, correct targets | 6 | 0.554 [0.463, 0.645] |
| Thalamus | Delay 0–1.2 s | Instruction-trained: instruction label, incorrect targets | 6 | 0.550 [0.490, 0.611] |
| Left ALM | W1 | Instruction-trained, instruction label | 7 | 0.562 [0.534, 0.590] |
| Left ALM | W1 | Instruction-trained, choice label | 7 | 0.615 [0.581, 0.649] |
| Left ALM | W1 | Choice-trained, choice label | 7 | 0.609 [0.567, 0.652] |
| Left ALM | W1 | Choice-trained, instruction label | 7 | 0.577 [0.523, 0.632] |
| Left ALM | W1 | Instruction-trained: instruction label, correct targets | 7 | 0.617 [0.583, 0.651] |
| Left ALM | W1 | Instruction-trained: instruction label, incorrect targets | 6 | 0.405 [0.323, 0.487] |
| Left ALM | Delay 0–1.2 s | Instruction-trained, instruction label | 7 | 0.579 [0.537, 0.622] |
| Left ALM | Delay 0–1.2 s | Instruction-trained, choice label | 7 | 0.584 [0.517, 0.651] |
| Left ALM | Delay 0–1.2 s | Choice-trained, choice label | 7 | 0.607 [0.544, 0.671] |
| Left ALM | Delay 0–1.2 s | Choice-trained, instruction label | 7 | 0.547 [0.454, 0.639] |
| Left ALM | Delay 0–1.2 s | Instruction-trained: instruction label, correct targets | 7 | 0.598 [0.527, 0.668] |
| Left ALM | Delay 0–1.2 s | Instruction-trained: instruction label, incorrect targets | 7 | 0.504 [0.386, 0.621] |

#### Synthetic signal injection

The injection used the saved held-out scores of the primary readout. Class labels were permuted within blocks of 20 consecutive scored targets, which preserves session structure and the realised composition of the classes in each block but keeps between-block structure and any effect already in the scores (the mean estimate with no added loss was −0.015 training SD) and does not reproduce the full history sequence (for example the spacing of light trials or the imbalance of light at *t* − 3); a loss of separation was added by shifting the scores of previous-light targets by ⍰Δ/2 for right and left instructions, and the primary analysis (session contrast, animal weighting, *t*-interval) was repeated for 2,000 draws per magnitude. With the realised labels the analysis reproduced the observed contrast exactly (absolute error 0), as a check of the implementation. The standard deviation of the estimate was 0.102 training SD. The percentages describe the detection of an additive, homogeneous shift on this fixed score sequence; they are conditional on the observed scores and the injection model, and are not a calibration of biological carryover.

**Table S11.** Synthetic detectability of a loss of instruction separation. Percentage of 2,000 draws in which the 95% interval of the contrast excluded zero (in either direction, and in the direction of a loss), and in which the 90% interval lay inside ±0.10 training SD. The injected loss is also given as a percentage of the history-blind separation (0.14 training SD).

| Injected loss | Percent of separation | Mean estimate | 95% interval excludes 0 (%) | Excludes 0, loss direction (%) | 90% interval in ±0.10 (%) |
|---|---|---|---|---|---|
| 0.00 | 0 | −0.015 | 4.0 | 3.0 | 1.2 |
| 0.05 | 36 | −0.065 | 8.5 | 8.3 | 0.8 |
| 0.10 | 72 | −0.115 | 17.9 | 17.9 | 0.7 |
| 0.15 | 108 | −0.165 | 31.8 | 31.8 | 0.3 |
| 0.20 | 144 | −0.215 | 48.1 | 48.1 | 0.1 |
| 0.30 | 216 | −0.315 | 74.7 | 74.7 | 0.0 |

### Supplementary Note 10. Search for an independent dataset

Seven criteria were fixed before the search: (C1) optogenetic perturbation of ALM or an equivalent premotor cortex on a minority of interleaved trials; (C2) per-trial chronology with light labels, so that unperturbed trials that follow perturbed and unperturbed trials can be identified; (C3) a per-trial instruction label; (C4) simultaneously recorded single-unit populations from thalamus or ALM, with at least three units per session; (C5) public access under a reuse licence; (C6) animals and sessions independent of DANDI:000009; and (C7) animal identity per session. A dataset counted as suitable only if all seven were met and the primary contrast could be specified before its carryover results were seen. We searched DANDI, CRCNS, Zenodo, Figshare, Dryad, OSF and DataCite by keyword, and the data statements of the ALM, thalamus and trial-history literature, and screened 28 candidates against the criteria using repository metadata, documentation files and publications; no data file was opened.

One candidate, a multi-session bilateral-ALM silicon-probe dataset with randomly interleaved left, right and bilateral early-delay photoinhibition (Zenodo record 10.5281/zenodo.6713616; CC-BY-4.0; about 74 GB), was documented as meeting all seven criteria. The assessment rests on its data-description document and publication, not on the files. Six others could not be classified from documentation (among them DANDI:000011, DANDI:000221 and DANDI:000363), and 21 failed at least one criterion, most often because the perturbation and the recording were in different cohorts, there was no trial chronology, or there was no per-trial instruction label. We did not validate on the candidate. Its recordings are from ALM, not thalamus, so they would test a different population and estimand from the primary endpoint; the criteria were met only at documentation level; trial adjacency would have to be re-derived because excluded trials can lie between a perturbed trial and its successor; and the volume (about 74 GB) would require a full download and a new prespecified analysis. The independent dataset search therefore ends with a documented limitation and no confirmation. The result of the primary analysis is not supported or contradicted by any independent data in this report.

## Notes

https://github.com/faraz-shamim/the-evolution-of-optogenetics

### Competing Interest Statement

The authors have declared no competing interest.

